# State-dependent coupling between population calcium fluorescence and electrophysiological delta oscillations across anesthetic conditions

**DOI:** 10.64898/2026.12.15.773297

**Authors:** Eric D. Melonakos, Elijah W. Keldsen, Nathan Philpot, Luke D. Richards, Clayton D. Rawson, Rachael P. Fisher, Ethan Whitt, Fangyun Tian, Emery N. Brown, Christa J. Nehs

## Abstract

Calcium imaging is increasingly used as a proxy for neural activity, yet the precision of this relationship relative to electrophysiological signals across pharmacologically distinct brain states remains poorly characterized. Simultaneous single-photon calcium imaging and electrophysiological recordings were used to investigate this relationship in Sprague Dawley rats (3 male, 3 female; 282.5–615.5 g) across 24 recording sessions spanning four anesthetic conditions. Calcium fluorescence was recorded at 30 Hz through a gradient-index (GRIN) lens implanted in the prelimbic cortex, and electroencephalogram (EEG) and local field potential (LFP) signals were recorded simultaneously at 2000 Hz via co-implanted electrodes. Animals were studied under three anesthetics with distinct molecular mechanisms: propofol (GABAergic potentiation), ketamine (NMDA receptor antagonism), and dexmedetomidine (*α*_2_-adrenoceptor agonism). Normalized population calcium fluorescence showed modest correlations with LFP power overall, with coupling strength and frequency dependence varying substantially by anesthetic: Dexmedetomidine produced the strongest calcium–LFP coherence during epochs dominated by delta oscillations, whereas propofol and ketamine showed weaker coherence relationships. These findings demonstrate that the relationship between calcium imaging signals and electrophysiological measures is strongly state- and anesthetic-dependent, implying differential coupling across anesthetic states. These results provide important guidance for studies combining optical and electrophysiological measurements, and underscore the need for empirical validation of the calcium–electrophysiology relationship before calcium fluorescence is interpreted as a surrogate for LFP or EEG activity in any given pharmacological state.

**SIGNIFICANCE STATEMENT:** Calcium imaging has been used to infer neural population activity, yet its validity as a proxy for electrophysiological signals has not been systematically evaluated across pharmacologically distinct brain states. Through single-photon calcium imaging with simultaneous EEG/LFP recordings across 24 sessions in rats, we show that the coherence between calcium signals and electrophysiological activity varies substantially across three anesthetics with distinct molecular targets: propofol, ketamine, and dexmedetomidine. Delta-oscillation–dominated activity under dexmedetomidine corresponded with stronger calcium/LFP coupling than other conditions, while coupling under propofol/ketamine was non-significant, establishing pharmacological dependency. These findings suggest that calcium signals cannot be interpreted independently of pharmacological context, and provide important guidance for studies that seek to use optical imaging as a surrogate for electrophysiology.

## INTRODUCTION

Calcium imaging has become one of the most widely adopted tools in systems neuroscience for monitoring neural activity, offering cellular-scale spatial resolution and compatibility with genetically encoded indicators that permit cell-type–specific interrogation. Recent studies have shown that calcium fluorescence signals faithfully reflect the underlying electrophysiological dynamics of the sampled neural tissue in some circumstances: that is, calcium activity serves as a reliable proxy for field potentials (Robbins et al., 2024). Yet the degree to which this assumption holds across different pharmacological and brain states has received comparatively little systematic scrutiny, and the conditions under which calcium dynamics diverge from electrophysiological measures remain incompletely understood.

This question is particularly consequential in the context of anesthesia research, where both calcium imaging and electrophysiology are used to characterize neural dynamics during states of reduced consciousness. Across a range of conditions associated with reduced awareness, cortical activity is dominated by large-amplitude slow oscillations (<1 Hz) that reflect alternating periods of neuronal silence and population firing (Toker et al., 2022). These slow oscillations are consistently observed during anesthetic-induced unconsciousness and have been proposed as electrophysiological signatures of disrupted cortical communication and diminished information integration (Brown et al., 2010). While the macroscopic features of slow oscillations are well characterized in electrophysiological recordings, the degree to which cellular-level calcium dynamics track these patterns, and whether this relationship is consistent across pharmacologically distinct anesthetics, remains an open and important question.

Different anesthetic agents induce unconsciousness through distinct molecular and circuit-level mechanisms, yet often produce superficially similar electrophysiological signatures. Propofol, a GABAergic anesthetic, is associated with the abrupt emergence of slow oscillations and fragmentation of cortical networks at the onset of unconsciousness (Purdon et al., 2013; Lewis et al., 2012). Ketamine, an NMDA receptor antagonist, likewise induces behavioral unresponsiveness accompanied by prominent slow-wave activity, though its effects on cortical dynamics differ mechanistically from those of GABAergic agents (Sleigh et al., 2019). Dexmedetomidine, an *α*_2_-adrenergic agonist, produces a sedative state characterized by slow and delta-frequency oscillations with prominent spindle-like features (Akeju et al., 2014; Akeju et al., 2016). Whether these mechanistically distinct anesthetics produce equivalent or divergent degrees of calcium–electrophysiology coupling has not been previously examined.

Prior work relating calcium signals to electrophysiological measures has relied predominantly on two-photon microscopy, which offers single-cell resolution but carries important practical constraints: it requires head fixation, restricts the imaging field to a small cortical window, and is not readily compatible with chronic freely-moving or lightly-restrained preparations (Wei et al., 2020; Bando et al., 2021). Moreover, most imaging–electrophysiology coupling studies have examined a single anesthetic agent, most commonly isoflurane (see Franceschini et al., 2010), leaving open the question of whether calcium–LFP relationships generalize across pharmacologically distinct brain states. The most directly relevant prior study, Tort-Colet et al. (2023), used two-photon calcium imaging with LFP recordings during isoflurane anesthesia in mice and reported strong correlations between neuropil calcium signals and electrophysiological measures. However, isoflurane acts through multiple mechanisms distinct from propofol, ketamine, and dexmedetomidine, and whether comparable relationships exist for these commonly used clinical anesthetics, particularly when assessed using single-photon imaging, was unknown.

Single-photon miniscope imaging addresses several constraints of two-photon microscopy: it is compatible with chronic head-mounted implants at low cost, does not require head fixation, and is increasingly used across experimental contexts for its accessibility and scalability (Skocek et al., 2018). However, the degree to which population calcium signals obtained via single-photon imaging correspond to electrophysiological measures, and how this coherence varies across pharmacologically distinct anesthetic states, has not been systematically characterized. Establishing the boundary conditions of calcium–electrophysiology coupling is essential for correctly interpreting calcium fluorescence data and for determining when calcium signals can and cannot serve as valid proxies for LFP or EEG activity.

In this study, we sought to characterize how the relationship between calcium activity and electrophysiological signals depends on anesthetic mechanisms. Using simultaneous single-photon calcium imaging and EEG/LFP recordings in the prelimbic cortex of rats, we compared propofol, ketamine, and dexmedetomidine across 24 recording sessions using a within-subject design. We quantified the temporal and spectral coherence between normalized calcium fluorescence signals and electrophysiological activity during baseline conditions and anesthetic-induced delta oscillations.

## MATERIALS AND METHODS

### Animal Care and Use

Three to eight-month-old Sprague Dawley rats (3 male, 3 female; 282.5–615.5 g; Charles River Laboratories; RRID:RGD_734476) were used in this study. A total of 24 recording sessions were conducted across four anesthetic conditions (dexmedetomidine high-dose: 6 sessions; dexmedetomidine low-dose: 6 sessions; propofol: 6 sessions; ketamine: 6 sessions), with each animal contributing one session per condition in a within-subject design in which each animal served as its own control during pre-infusion baseline versus drug-infusion epochs. This within-subject design substantially increases statistical sensitivity relative to between-subject designs of equivalent animal number, which is standard practice in within-animal pharmacological studies (Cohen, 1988). Recording sessions ranged from 140–160 minutes each, encompassing an approximately 20-minute pre-infusion baseline and the full drug infusion and post-infusion period, yielding approximately 6.9 million calcium imaging frames across all sessions. Animals were maintained in a temperature- and humidity-controlled AAALAC-accredited facility on a 12:12 h light–dark cycle (lights on at 07:00; ZT0) and were individually housed post-surgery to prevent damage to implants. All experiments were conducted during the light phase between approximately ZT 7.5 and ZT 10 to minimize circadian variability in baseline cortical activity. All animal procedures were performed in accordance with the [Author University] animal care committee’s regulations. The study was not powered to detect sex differences in calcium–LFP coupling; sex was therefore treated as a demographic variable rather than an experimental factor.

Sample sizes were determined based on an a priori power analysis informed by prior literature assessing calcium-electrophysiology coupling and anesthetic-induced LFP alterations. Prior within-subject studies evaluating targeted modulation of cortical dynamics during dexmedetomidine and ketamine anesthesia have utilized cohorts of 7 to 9 subjects (Melonakos et al., 2021). Furthermore, assessments of LFP-calcium coherence under anesthesia have reported large effect sizes and high correlations (*r* > *0*.*45*) (Tort-Colet et al., 2023). Power calculations established that an *n* = *6* within-subject cohort achieves standard statistical power (*1* − *β* ≥ *0*.*8*) to detect the large effect sizes (Cohen’s *d* ≥ *1*.*45*, *α* = *0*.*05*) characteristic of anesthetic-induced coherence shifts.

### Injection of Adeno-Associated Virus (AAV) to Induce GCaMP7f Expression

Anesthesia was induced and maintained with approximately 3% isoflurane in 100% oxygen. In addition to isoflurane, some rats received a subcutaneous injection of 0.25% Marcaine with 1:200,000 epinephrine (200-400 μL) in the scalp. Rats were secured in a stereotaxic frame (David Kopf Instruments, Tujunga, CA; RRID:SCR_008597). A heating pad maintained the animal’s body temperature at 37°C throughout the surgery. A microdrill was used to make a craniotomy over the right prefrontal cortex (PFC) (AP: 2.5-2.9 mm, ML: 1.64-1.9 mm), and a syringe pump was used to inject 250 nL of pGP-AAV-syn-jGCaMP7f-WPRE (AAV9 serotype; Addgene, Watertown, MA; RRID:Addgene_104488) at an 18° angle at a distance of -2.33 to -2.7, -2.58 to -3.0, and -2.84 to -3.3 mm into the prelimbic cortex (PrL) of the PFC (750 nL total; virus titer approximately 1.88×10^12^ to 2.53×10^12^ GC/mL). For post-operative care, rats were given carprofen (4 mg/kg) and subcutaneous saline every 24 hours for 3 days. Rats were given at least 7 days to recover before the second surgery and were housed individually for the rest of the study.

### Surgical Implantation of EEG and Electromyogram (EMG) Electrodes

In a second surgery, after the same initial setup as the AAV injection surgery, a microdrill was used to make craniotomies over the right PFC (AP: 2.67 to 2.9 mm, ML: 1.75 to 1.9 mm), right parietal cortex (PC) (AP: -3.54 to -3.84 mm, ML: -2.03 to 2.2 mm), and cerebellum (CB) (AP: -9.2 to -11.17 mm, ML: 0.0 mm) for electrodes and a GRIN lens. EEG electrodes (0.005-inch stainless steel; A-M Systems, Sequim, WA; RRID:SCR_016093) were hooked under the skull at the craniotomies so they were over the PFC, PC, and CB (reference electrode). A ground screw was placed over the CB, and 3 anchor screws (1.59 mm diameter, 3.2 mm long, Stoelting Co. Wood Dale, IL) were inserted in the parietal and interparietal bones. Two EMG electrodes (0.002-inch seven stranded stainless steel; A-M Systems, Sequim, WA) were implanted between the nuchal muscles. EEG leads, ground and anchor screws, and the electrode interface board (EIB-8, Neuralynx) were fixed using dental cement (Teets Dental Cement, A-M Systems, Sequim, WA).

### GRIN Lens Implantation

During the same surgery in which the EEG electrodes were implanted, a relay GRIN lens (0.6 mm diameter, 7.3 mm length) was also implanted in the right PrL. Prior to the surgery, a tetrode was epoxied on the side of the lens that would face medially, with the uninsulated tip of the tetrode level with the tip of the GRIN lens. All four wires in the tetrode were routed to the same channel on the electrode interface board, effectively making them one electrode. In order to make space for the GRIN lens/tetrode, a tract was created by tunneling with a 26 gauge needle (distances of -2.12 to -2.3 mm), and a hole was created by aspirating brain tissue with a 23 gauge blunt needle (distances of approximately -2.0 mm). Surgical sponges were used to remove blood from the hole until hemostasis occurred. Both tunneling and aspiration were done at an angle of 18°, and the GRIN lens was inserted at an angle of 18°. As the GRIN lens was lowered, calcium images were acquired in order to provide confidence that the implant location would be over fluorescent neurons. This resulted in implantation distances of approximately -3.0 to -4.3 mm. Rats were 3–8 months old at the time of experiments. For post-operative care, rats were given carprofen (4 mg/kg) and saline every 24 hours for 3 days. Oral amoxicillin, diluted in the rats’ drinking water, was also given for one week. Rats were given at least 7 days to recover before experiments.

### Individual Housing

Following surgical microinjection of the virus, animals were housed individually for the duration of the study. Group housing makes it more difficult to identify individual subjects and poses substantial risk of implant dislodgement, infection, and optical pathway damage through social conflict, standard precaution in chronic head-mounted recording preparations (Skocek et al., 2018). The possible influence of individual housing on cortical dynamics cannot be entirely excluded; however, the within-subject design, each animal’s pre-infusion baseline serves as its own control, minimizes the impact of any housing-related differences on the primary comparisons of interest.

### Experimental Procedure

Prior to the commencement of each experimental session, the lateral tail vein was cannulated under brief isoflurane anesthesia to allow for intravenous (IV) administration of the anesthetic agent. Following cessation of isoflurane delivery, animals were allowed to recover for at least one hour to ensure complete clearance of residual isoflurane and to allow physiological parameters to stabilize at a drug-free baseline. Then, each experimental session was initiated with at least 20-minutes of a pre-infusion baseline recording period to establish the animal’s spontaneous cortical activity in the absence of anesthesia. Following this baseline, the assigned anesthetic was administered via an infusion pump (PHD ULTRA, Harvard Apparatus, Holliston, MA). Continuous IV infusion was maintained for the durations specified for each agent (high-dose dexmedetomidine: 10 mins; low-dose dexmedetomidine: 45 mins; ketamine: 30 mins; propofol: 40 mins). Following completion of the infusion, the animals were turned on their side to measure time to return of righting reflex (RORR). In one low-dose dexmedetomidine experiment, the rat did not lose its righting reflex; thus, time to return to movement was used instead. Electrophysiological and calcium imaging data were recorded continuously throughout the baseline, infusion, and post-infusion recovery periods. Behavioral monitoring was maintained throughout the session, with loss of righting reflex (LORR) (or movement) serving as the primary indicator of anesthetic-induced unconsciousness. Recording continued uninterrupted through the duration of the LORR (or movement) and for at least approximately 20-minutes beyond the RORR (or movement) to ensure capture of the full transition from deep anesthesia back to a post-anesthetic baseline state. This standardized approach ensured that the comparison between control and treatment periods was anchored by objective behavioral and electrophysiological markers, minimizing the confounding effects of inter-animal variability in drug metabolism and recovery kinetics. This was a within-subject experimental design (nonrandom); each rat received all of the drug conditions, with at least 3 days of rest between experiments.

### Histology

Rats were anesthetized with 3-5% isoflurane, and electrolytic lesions were performed using the tetrode channel to mark the location of the tip of the tetrode in the brain (30 μA stimulation for 30 s). Rats were then transcardially perfused with 1x Dulbecco’s Phosphate-Buffered Saline (14080055, Thermo Fisher Scientific, Waltham, MA) followed by 10% formalin (16004-128, VWR International, Radnor, PA) for brain tissue fixation. Brains were extracted, and 50 µm sections were cut using a vibratome (Leica VT1000 S, Deer Park, IL) and mounted on slides with DAPI mounting medium. Slides were imaged using a fluorescent microscope (Zeiss Axio Imager M2; RRID:SCR_024706) and the DAPI and TagGFP (for GCaMP7f imaging) channels. Due to the presence of calcium in the perfusion medium, no antibodies were needed to detect GCaMP7f fluorescence.

### Data Analysis

#### TTL-Based Synchronization

Electrophysiological recordings (Neuralynx Digital Lynx SX; sampling rate, 2,000 Hz) and calcium imaging data (Labmaker UCLA Miniscope V4; frame rate, 30 Hz; RRID:SCR_021480) were synchronized using the toggling on/off of TTL pulses that are generated by the UCLA Miniscope data acquisition system (Open Ephys) with each frame acquisition. These TTL pulses were routed to the TTL I/O ports on the Neuralynx system, which allowed timestamped events to be created for every change in TTL state. Thus, the event timestamps representing miniscope frame captures were directly relatable to the electrophysiology timestamps. TTL events were then extracted from Neuralynx event logs by identifying alternating port value labels (0x0000/0x0001), where each transition marked the onset of a single calcium imaging frame. Synchronization integrity was verified by confirming strict alternation of TTL states across the entire recording; any non-alternating sequence was treated as a criterion for exclusion. This check passed in all recordings. In addition, as a quality control step, recordings in which any inter-pulse interval exceeded 65 ms (approximately twice the nominal 33.3 ms frame period) would have had missing TTL timestamps linearly interpolated at the nominal frame rate, with the corresponding frames flagged as low-confidence intervals and excluded from spectral analyses; again, no such gaps were detected in any recording in the present dataset.

### Software Timestamp Characterization and Dropped Frame Detection

The UCLA Miniscope acquisition software (v.1.11) logs a timestamp file containing, for each saved frame, a monotonically increasing integer frame index and a system clock timestamp (in milliseconds). As previously described for this platform (Skocek et al., 2018), these software timestamps are subject to high inter-frame interval variability and do not capture frames lost during USB transfer, precluding their direct use for frame-level timing.

To identify dropped frames across all recordings, we computed a clock differential trace for each session:

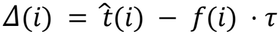

where *t̂*(*i*) is the software timestamp of the *i*-th saved frame (in seconds), *f*(*i*) is the integer frame index and *τ* is the expected frame period. Dropped frames produce discrete upward steps of *τ* (∼33 ms) in this trace; steps were detected by thresholding the first difference of *Δ*(*i*) at *τ*/*2* = 16.7 ms, which provides greater than an order of magnitude separation from the per-frame increment of smooth background drift (∼0.27 ms). Results were validated against the frame-count discrepancy *ΔN* = |*len*(*t*) − *len*(*f*)|, which agreed with step-detection counts in all sessions. For sessions in which dropped frames were detected, the corresponding orphaned TTL timestamp was removed prior to cross-modal alignment.

Frame loss was exceptionally rare: of approximately 6.9 million frames acquired across N = 24 sessions (dexmedetomidine 4.5 μg/kg/min: *n* = *6*; dexmedetomidine 0.3 μg/kg/min: *n* = *6*; propofol: *n* = *6*; ketamine: *n* = *6*), 22 frames were dropped in total (0.00032%), occurring in 11 of 24 sessions as isolated 1–6 frame events (median: 1 per affected session). Thirteen of 24 sessions had zero dropped frames.

### TTL-Based Frame Timing and Cross-Modal Alignment

For all subsequent analyses, frame timing was derived exclusively from the Neuralynx TTL timestamps rather than from the software clock. Because TTL timestamps derive directly from the Neuralynx hardware clock rather than the Miniscope software clock, they are immune to software clock drift and inter-frame jitter, providing a hardware-synchronized time base for each individual frame. The electrophysiological sample index corresponding to each calcium imaging frame was determined by minimizing the absolute temporal distance between the TTL timestamp of the *k*-th calcium frame and the continuous electrophysiology time vector:

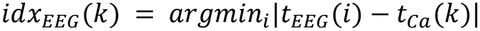

where *t_Ca_*(*k*) denotes the Neuralynx TTL timestamp of the k-th calcium imaging frame and *t_EEG_*(*i*) denotes the time of the i-th electrophysiological sample. This nearest-neighbor alignment achieves sub-sample precision given the 2,000 Hz electrophysiology sampling rate (sample period: 0.5 ms), which is small relative to the 33.3 ms calcium imaging frame period. Following alignment, both modalities were treated as sharing a common time base at the miniscope frame rate (30 Hz) for all subsequent analyses.

### Preprocessing of Calcium Imaging Data

Images were cropped to include areas with high standard deviation. Raw calcium movies were motion-corrected using the NoRMCorre algorithm implemented in CaImAn (Giovannucci et al., 2019; RRID:SCR_016697). Population calcium fluorescence signal *F*(*t*) was computed across all pixels within a cropped GRIN lens field of view for each session, yielding a continuous measure of aggregate cortical calcium dynamics representing the integrated activity of the local neuronal population sampled by the lens. Fluorescence normalization employed the *ΔF*/√*F* transformation to account for noise characteristics:

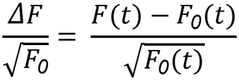

where the baseline fluorescence *F_0_*(*t*) was estimated as the 8th percentile of fluorescence values within a 5-second sliding window centered at time *t*.

### Signal Filtering

Both electrophysiological and calcium signals were bandpass filtered to isolate delta-wave activity. A second-order Butterworth filter was designed with cutoff frequencies *f_low_* = *0*.*5* Hz and *f*_ℎ*ig*ℎ_ = *4* Hz. Zero-phase filtering was achieved via bidirectional application, yielding an effective fourth-order response with zero phase distortion. To mitigate edge transients, 5 seconds were trimmed from each signal boundary after filtering.

### Multitaper Spectral Analysis

Time–frequency power spectra were computed using the multitaper method (Prerau et al., 2017). Signals were sampled at 30 Hz and segmented into 30 s windows (900 samples) with a 3 s step size, providing a balance between temporal resolution and spectral stability. Spectral estimates were obtained using discrete prolate spheroidal sequence (DPSS) tapers with a time–bandwidth product of *NW* = *2*, resulting in *K* = *3* tapers. This parameter choice provides moderate spectral smoothing while preserving frequency resolution, which is appropriate for resolving low-frequency physiological rhythms. Within each window, the signal was detrended by removing the mean (constant detrending), and individual taper estimates were combined using equal weighting.

Spectral power was computed over the frequency range of 0–15 Hz and converted to decibel units *P_dB_* = *10log_10_*(*S*). For downstream analysis, power was restricted to the delta band (0.5–4 Hz), which captures delta-wave activity commonly associated with large-scale neural synchrony and state-dependent dynamics. Mean delta power was calculated by averaging across both frequency and time.

### Demarcation of Control and Treatment Periods

Each experimental session consisted of a pre-infusion baseline period followed by continuous intravenous (IV) drug infusion. We recorded simultaneous electrophysiology (EEG/LFP) and calcium imaging in six adult rats (3–8 months old) across four anesthetic conditions: dexmedetomidine (high dose: 4.5 μg/kg/min for 10 min; low dose: 0.3 μg/kg/min for 45 min), ketamine (2 mg/kg/min for 30 min), and propofol (0.8 mg/kg/min for 40 min). At least one hour prior to anesthesia experiments, the lateral tail vein of the rats was cannulated for intravenous administration of the anesthetic. A 20-minute pre-infusion baseline preceded each infusion. Control (pre-drug) and treatment (drug-effect) periods were defined for each experiment based on published pharmacokinetic/pharmacodynamic (PK/PD) data and individual signal quality, as detailed below.

### General Principles

Across all conditions, several principles guided period selection. First, the control period was drawn exclusively from the pre-infusion epoch to ensure a drug-free baseline. Second, treatment onset was conservatively delayed beyond the predicted time to effect-site equilibration for each agent. Third, subject-specific adjustments to both windows were made based on signal quality inspection (excluding motion artifacts, electrical noise, or signal dropout) while remaining within pharmacologically valid bounds. Fourth, treatment epochs were verified by spectrogram inspection to confirm stable drug-induced EEG signatures before inclusion. Together, these criteria ensure that comparisons between control and treatment periods reflect pharmacologically driven differences in neural dynamics rather than artifacts of drug equilibration or signal quality.

#### Dexmedetomidine

Dexmedetomidine is a highly selective *α*_2_-adrenoceptor agonist that produces sedation via inhibition of noradrenergic neurons in the locus coeruleus (Weerink et al., 2017). In chronically instrumented rats, its pharmacokinetics follow a two-compartment model with a distribution half-life of approximately 6–9 minutes and a terminal elimination half-life of 2–3 hours (Weerink et al., 2017). Dexmedetomidine produces progressive EEG slowing with increased delta-band (0.5–3.5 Hz) amplitude (Bol et al., 1997). Steady-state plasma concentrations during constant infusion in rats are reached within approximately 3–4 distribution half-lives (∼20–40 min), with full sedative EEG effects stabilizing within 10–15 minutes of infusion onset (Bol et al., 1997). Desensitization to dexmedetomidine’s behavioral effects has been documented during prolonged infusion, attributed to *α*_2_-receptor downregulation (Hayashi Y, 1995). For the high-dose condition (4.5 μg/kg/min, 10-min infusion), the control period spanned minutes 1–20 of the pre-infusion baseline, and the treatment period began at approximately minute 28 (i.e., ∼8 min after infusion onset at minute 20), extending through minutes 75–90. For the low-dose condition (0.3 μg/kg/min, 45-min infusion), the control period was defined to begin no earlier than 5 minutes after infusion onset and to capture the epoch of sustained sedation during the longer infusion. In both conditions, the onset buffer exceeds the minimum time required for effect-site equilibration based on the 6–9-minute distribution half-life and the 10–15-minute time to stable EEG effect reported by Bol et al. (1997).

#### Ketamine

Ketamine is a non-competitive NMDA receptor antagonist that produces dissociative anesthesia with rapid CNS penetration due to high lipid solubility and low protein binding (Zanos et al., 2018). Following IV administration, the concentration-time profile exhibits an initial distribution (alpha) phase of 10–15 minutes during the period of maximal anesthetic effect, followed by terminal elimination with a half-life of approximately 38–75 minutes in young adult rats (Maxwell et al., 2006; Veilleux-Lemieux et al., 2013). Ketamine is rapidly N-demethylated to the active metabolite norketamine (∼20–30% parent potency), which appears in plasma within 2–3 minutes and peaks at approximately 30 minutes (Mion, 2013; Zanos et al., 2018). Unlike GABAergic agents, ketamine increases gamma oscillatory power and may increase the bispectral index rather than producing generalized EEG slowing (Mion, 2013). Dose requirements decrease during continuous infusion due to norketamine accumulation (Idvall et al., 1979). For the ketamine condition (2 mg/kg/min, 30-min infusion), the control period was drawn from the pre-infusion baseline (minutes 1–20), with subject-specific start times adjusted for signal quality. The treatment period began approximately 10–20 minutes after infusion onset, typically spanning minutes 30–60 of the recording. This onset buffer accounts for the 10–15-minute alpha-phase redistribution half-life, the initial cardiovascular stimulation transient (which peaks within minutes and resolves within ∼15 min; Pfizer label), and the time required for norketamine to reach meaningful plasma concentrations (∼30 min).

#### Propofol

Propofol is an IV GABAergic anesthetic with extremely rapid blood–brain equilibration due to high lipid solubility. Its pharmacokinetics in rats are nonlinear, following a two-compartment model with Michaelis-Menten (saturable) elimination (Ihmsen et al., 2005). The initial distribution half-life is 2–4 minutes. Propofol produces dose-dependent EEG slowing with progression from increased slow-wave amplitude to burst suppression; however, an excitatory EEG transient (spike patterns) occurs shortly after infusion onset before stable depression is established (Schwilden et al., 1983). Critically, Ihmsen et al. (2005) demonstrated acute pharmacodynamic tolerance to propofol’s EEG effects during 90-minute constant-rate infusions in rats, requiring progressively increasing plasma concentrations to maintain a constant median EEG frequency. For the propofol condition (0.8 mg/kg/min, 40-min infusion), the control period spanned minutes 0–21 of the pre-infusion baseline. Despite propofol’s rapid effect-site equilibration, we employed a conservative treatment onset buffer of approximately 13–20 minutes post-infusion onset (treatment windows typically beginning at minutes 33–55 of the recording). This extended buffer accounts for three factors: (1) nonlinear, saturable elimination that delays true steady-state plasma concentrations; (2) the excitatory EEG transient preceding stable hypnotic depression (Schwilden et al., 1983); and (3) acute pharmacodynamic tolerance development, which means the late minutes of infusion may not represent the stable drug-effect epoch (Ihmsen et al., 2005).

### Signal Normalization

Following filtering, both signals were *z*-score normalized using global parameters computed from the concatenation of control (*C*) and treatment (*T*) epochs:

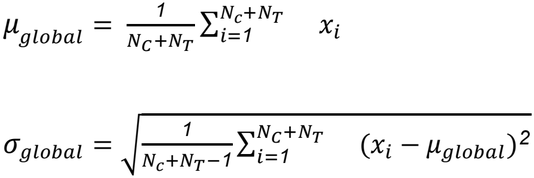

The normalized signal was then computed as:

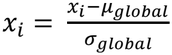

### Welch Coherence Analysis

Magnitude-squared coherence between signals *x*(*t*) and *y*(*t*) was computed using Welch’s averaged periodogram method:

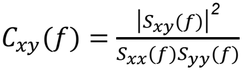

where *S_xy_*(*f*) is the cross-spectral density and *S_xx_*(*f*), *S_yy_*(*f*) are the auto-spectral densities. Mean coherence was computed by averaging within the delta-wave band (0.5-4 Hz). Inferential statistical analyses were performed on subject-level scalar metrics rather than on individual time-frequency bins. For coherence analyses, Welch coherence estimates were computed within the 0.5–4 Hz band and averaged across frequencies to yield a single mean coherence value per epoch for statistical comparison. Short-window time-frequency coherograms were used for qualitative visualization only and were not subjected to pixelwise statistical inference.

### Multitaper Coherence Analysis

Time-frequency coherence was estimated using the multitaper method to generate high-resolution coherograms for qualitative visualization and robust group-level aggregation. While standard power spectra were computed using 30-second windows (*NW* = *2*, *K* = *3*), coherograms were generated using 5-second windows with 50% overlap to better capture the transient temporal dynamics of drug-induced state transitions. For these estimates, we applied a time-bandwidth product of *NW* = *3*, resulting in *K* = *5* tapers. This parameterization prioritized spectral smoothing and variance reduction over frequency resolution, which is appropriate for resolving broader coherence trends within the 0.5–4.0 Hz delta band.

### Correlation Analysis with Autocorrelation Correction

Sample-by-sample Pearson product-moment correlation coefficients were computed between aligned signals. The sample correlation coefficient is:

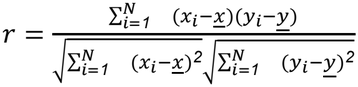

Standard significance tests assume independent observations, an assumption violated by temporal autocorrelation. The effective sample size *N_eff_* was estimated following (Pyper & Peterman, 1998):

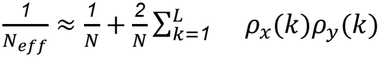

where *ρ_x_*(*k*) and *ρ_y_*(*k*) are the sample autocorrelation functions at lag *k*, computed via FFT (max lags *L* = *100*). Significance was assessed using the test statistic:

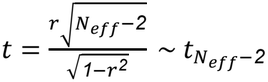

Confidence intervals were computed via Fisher’s *z*-transformation:

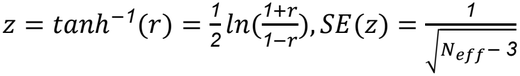

The 95% CI were calculated by the following: [*tan*ℎ^−^*^1^*(*z* − *1*.*96* ⋅ *SE*), *tan*ℎ^−^*^1^*(*z* + *1*.*96* ⋅ *SE*)].

### Cross-Correlation Analysis

Temporal lead-lag relationships were examined using the normalized cross-correlation function:

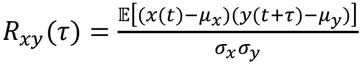

Lags were converted to seconds by *τ* = *k*/*f_s_*. Analysis was restricted to |*τ*| ≤ *10* s. The optimal lag was extracted using: *τ_opt_* = *argmax_τ_R_xy_*(*τ*); positive *τ* indicates calcium activity following electrophysiology.

### Spatial Dependence Analysis

To assess the spatial specificity of calcium-electrophysiology coupling, coherence was computed between prefrontal cortex calcium signals and electrophysiological recordings obtained at varying distances from the calcium imaging site. Three channel configurations were analyzed, ordered by proximity to the GRIN lens implanted in the prelimbic cortex (PrL):

1. PrL-LFP: Local field potential recorded from an electrode epoxied to the GRIN lens, referenced to the cerebellar electrode.
2. PFC-EEG: EEG recorded from the prefrontal cortex surface electrode, implanted in the same craniotomy as the GRIN lens. This electrode was also referenced to the cerebellar electrode.
3. CB-EEG: EEG recorded from the cerebellar electrode, referenced to the parietal cortex electrode.

For each subject and channel configuration, coherence was computed separately for control and treatment epochs using the same bandpass filtering (0.5–4 Hz) and Welch’s method coherence estimation described above. The Friedman test ranks observations within each subject and requires no normality assumption, making it the appropriate test for this within-subject design. Where the Friedman test indicated a significant effect (p < 0.05), PrL-LFP was compared with each of the other two channels were evaluated using Wilcoxon signed-rank tests, with p-values corrected for multiple comparisons using the Benjamini-Hochberg false discovery rate (BH-FDR) procedure at *q* = *0*.*05*. Effect sizes for all Wilcoxon comparisons were quantified using Cohen’s d for paired samples, computed as the mean of the paired differences divided by their standard deviation. Given *n* = *6* paired observations, the minimum attainable two-tailed Wilcoxon p-value is 0.031, corresponding to all six differences being in the same direction.

### Population-Level Statistical Analysis

All statistical tests used *α* = *0*.*05* unless otherwise noted.

#### Bootstrap confidence intervals

CIs for population statistics were estimated using the percentile bootstrap with *B* = *5*,*000* iterations. For each bootstrap sample *b* = *1*, ⋯, *B*, *n* subjects were sampled with replacement, yielding bootstrap statistic *θ̂*^(*b*)^. Following established population coherogram analysis protocols (Melonakos et al, 2021), at each time-frequency bin (*f*, *t*), within-subject differences *Δ_i_* = *C_i_*^(*T*)^(*f*, *t*) − *C_i_*^(*C*)^(*f*, *t*) were computed. Bootstrap resampling (*B* = *5*,*000*) determined significance by whether the 95% CI excluded zero.

#### Paired comparisons

Within-condition comparisons used the Wilcoxon signed-rank test statistic:

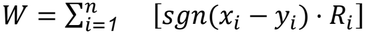

where *R_i_* is the rank of |*x_i_* − *y_i_*|.

#### Effect sizes

Cohen’s *d* for paired samples was computed as:

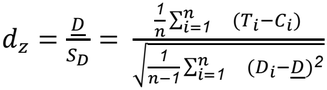

where *D_i_* = *T_i_* − *C_i_*. Interpretation: |*d*| < *0*.*2*, negligible; *0*.*2* ≤ |*d*| < *0*.*5*, small; *0*.*5* ≤ |*d*| < *0*.*8*, medium; |*d*| ≥ *0*.*8*, large (Cohen, 1988). Multiple comparison correction. When testing across drug conditions, *p*-values were corrected using the Benjamini-Hochberg procedure controlling the false discovery rate at *q* = *0*.*05*.

### Between-condition analysis of drug-induced coupling changes

We carried out an analysis to quantify the size of the anesthetic-induced change in calcium-LFP coupling varied across conditions. For each rat and condition we computed a change score, the treatment value minus the control value, for two coupling measures. The first was band-averaged delta-wave coherence, defined as the mean magnitude-squared coherence between 0.5 and 4.0 Hz estimated with Welch’s method on the bandpass-filtered signals. The second was peak cross-correlation magnitude, the maximum of the normalized cross-correlation within a window of ±10 s. Both were computed exactly as in the within-condition analyses. Every rat was recorded under all four conditions, which gave 24 sessions and a complete within-subject design of six rats measured across four conditions for each measure.

Welch’s method served as the primary coherence measurement. We then checked whether the choice of measurement mattered by repeating the coherence change-score analysis on the multitaper coherogram region-of-interest values that underlie Figures 6 through 9 (time-bandwidth product NW = 3, five tapers, 5-s windows, 50% overlap, averaged over 0.5 to 4.0 Hz). The two coherence methods gave nearly the same answer at the level of the individual session. Their change scores correlated at Pearson r = 0.998 (Spearman ρ = 0.997) across all 24 sessions, and the between-condition tests described below reached the same conclusion under either one. We therefore report the Welch-based coherence results in the main text and treat the multitaper analysis as a robustness check. Cross-correlation is not a spectral coherence estimate and was unaffected by this comparison.

We expected the coupling change to be largest under high-dose dexmedetomidine, smaller under low-dose dexmedetomidine, and smallest under the two non-dexmedetomidine agents. Ketamine and propofol were not differentiated in advance and were given equal rank. We tested this ordered alternative, high-dose dexmedetomidine above low-dose dexmedetomidine above ketamine and propofol, with Page’s L trend test. The order came from the dose and mechanism hypothesis and was not adjusted after inspecting the results. Significance was evaluated with the normal approximation to L and reported one-sided, to match the directional hypothesis. Because the relative position of ketamine and propofol was undetermined, we ran the test under both strict orderings and confirmed that the trend did not depend on that choice. High-dose dexmedetomidine was compared with each of the other three conditions by paired t-test, Holm-corrected across the three contrasts. Paired Cohen’s d is reported as the effect size.

### Code Accessibility

Custom analysis code was developed and executed on Microsoft Windows 11 Pro (Version 10.0.26200, Build 26200) using Python 3.10 (RRID:SCR_008394) using NumPy (RRID:SCR_008633), SciPy (RRID:SCR_008058), Pandas (RRID:SCR_018214), Matplotlib (RRID:SCR_008624), Statsmodels (RRID:SCR_016074), and CaImAn (Giovannucci et al., 2019; RRID:SCR_016697). Multitaper spectral analysis used code adapted from the Prerau Lab (Prerau et al., 2017). Analyses were run in a controlled Python environment with fixed package versions. Individual scripts corresponding to specific analyses were executed as needed following a consistent processing order from data preprocessing through statistical analysis and figure generation. The code/software described in the paper is freely available online at [URL redacted for double-blind review]. The code is available as Extended Data.

## RESULTS

### Primary Hypothesis-Driven Analyses

We examined the effects of three anesthetic agents—dexmedetomidine (two doses), ketamine, and propofol—on the functional coupling between PrL LFP (unless otherwise noted) and PrL normalized population calcium fluorescence in the delta-band frequency range (0.5–4.0 Hz). (Note: superscripts on p-values indicate rows in Table 2 where statistical details can be found.)

**Table 1.** Pharmacokinetic and pharmacodynamic parameters informing period selection. Summary of PK/PD properties for each anesthetic condition used in this study. Distribution and elimination half-lives (t½) are based on published rat intravenous administration data. Time to stable EEG reflects the reported latency from infusion onset to sustained drug-induced electroencephalographic signatures. Treatment onset buffer indicates the minimum delay imposed between infusion onset and the start of the treatment analysis window for each condition, selected to ensure effect-site equilibration and stable drug-induced neural dynamics.

| Anesthetic | Infusion Duration | Distribution t½ | Elimination t½ | Time to Stable EEG | Treatment Onset Buffer |
|---|---|---|---|---|---|
| High-dose Dex (4.5 µg/kg/min) | 10 min | 6–9 min | 2–3 hr | 10–15 min | ≥8 min |
| Low-dose Dex (0.3 µg/kg/min) | 45 min | 6–9 min | 2–3 hr | 10–15 min | ≥5 min |
| Ketamine (2 mg/kg/min) | 30 min | 10–15 min | 38–75 min | 5–15 min | 10–20 min |
| Propofol (0.8 mg/kg/min) | 40 min | 2–4 min | 4–7 hr | 3–5 min | 13–20 min* |

\*Extended buffer accounts for nonlinear PK, excitatory EEG transient, and acute tolerance development (Ihmsen et al., 2005).

**Table 2.** Superscript letters in the Results section correspond to the rows in this table. All within-condition paired comparison used Wilcoxon signed-rank tests (*n* = *6* per condition). Normality was not assumed. Bootstrap confidence intervals for paired differences were estimated using the percentile method (B = 5,000). Cohen’s d effect sizes and Friedman chi-squared statistics are reported in the Results text alongside each test.

| Superscript | Data Structure | Type of Test | Power (Confidence Interval) |
|---|---|---|---|
| High-dose dexmedetomidine |  |  |  |
| a | Not assumed | Wilcoxon signed-rank | 95% CI of difference: [6.4315, 8.7214] |
| b | Not assumed | Wilcoxon signed-rank | 95% CI of difference: [2.8324, 8.7837] |
| c | Not assumed | Wilcoxon signed-rank | 95% CI of difference: [0.1051, 0.3022] |
| d | Not assumed | Wilcoxon signed-rank | 95% CI of difference: [0.1278, 0.4065] |
| e | Not assumed | Wilcoxon signed-rank | 95% CI of difference: [0.1987, 0.3493] |
| Low-dose dexmedetomidine |  |  |  |
| f | Not assumed | Wilcoxon signed-rank | 95% CI of difference: [2.1027, 4.9307] |
| g | Not assumed | Wilcoxon signed-rank | 95% CI of difference: [0.3188, 6.5723] |
| h | Not assumed | Wilcoxon signed-rank | 95% CI of difference: [0.0420, 0.1748] |
| i | Not assumed | Wilcoxon signed-rank | 95% CI of difference: [0.0605, 0.2076] |
| j | Not assumed | Wilcoxon signed-rank | 95% CI of difference: [-0.0025, 0.2026] |
| Ketamine |  |  |  |
| k | Not assumed | Wilcoxon signed-rank | 95% CI of difference: [4.6050, 6.5780] |
| l | Not assumed | Wilcoxon signed-rank | 95% CI of difference: [-1.1764, 3.9427] |
| m | Not assumed | Wilcoxon signed-rank | 95% CI of difference: [-0.0193, 0.1299] |
| n | Not assumed | Wilcoxon signed-rank | 95% CI of difference: [-0.0460, 0.1508] |
| o | Not assumed | Wilcoxon signed-rank | 95% CI of difference: [0.0610, 0.2944] |
| Propofol |  |  |  |
| p | Not assumed | Wilcoxon signed-rank | 95% CI of difference: [4.7975, 7.0108] |
| q | Not assumed | Wilcoxon signed-rank | 95% CI of difference: [1.1507, 3.8168] |
| r | Not assumed | Wilcoxon signed-rank | 95% CI of difference: [0.0032, 0.0878] |
| s | Not assumed | Wilcoxon signed-rank | 95% CI of difference: [-0.0133, 0.0873] |
| t | Not assumed | Wilcoxon signed-rank | 95% CI of difference: [0.0254, 0.2540] |
| Group-level Coherogram ROI (0.5–4 Hz) |  |  |  |
| u | Not assumed | Wilcoxon signed-rank | 95% CI of difference: [0.1002, 0.3024] |
| v | Not assumed | Wilcoxon signed-rank | 95% CI of difference: [0.0390, 0.1673] |
| w | Not assumed | Wilcoxon signed-rank | 95% CI of difference: [-0.0198, 0.1268] |
| x | Not assumed | Wilcoxon signed-rank | 95% CI of difference: [0.0046, 0.0824] |
| Spatial Specificity Analysis |  |  |  |
| y | Not assumed | Friedman test | Kendall's W = 0.53 |
| z | Not assumed | Friedman test | Kendall's W = 0.36 |
| α | Not assumed | Post-hoc Wilcoxon signed-rank, BH-FDR | High-dose Dex, control: PrL-LFP vs PFC-EEG [+0.003, +0.027], vs CB-EEG [−0.001, +0.024] |
| β | Not assumed | Friedman test | Kendall's W = 0.78 |
| γ | Not assumed | Friedman test | Kendall's W = 0.86 |
| δ | Not assumed | Post-hoc Wilcoxon signed-rank, BH-FDR | Low-dose Dex, control: PrL-LFP vs PFC-EEG [+0.008, +0.028], vs CB-EEG [+0.005, +0.025] |
| ε | Not assumed | Post-hoc Wilcoxon signed-rank, BH-FDR | Low-dose Dex, treatment: PrL-LFP vs PFC-EEG [+0.026, +0.170], vs CB-EEG [+0.013, +0.158] |
| **ζ** | Not assumed | Friedman test | Kendall's W = 0.44 |
| η | Not assumed | Friedman test | Kendall's W = 0.86 |
| θ | Not assumed | Post-hoc Wilcoxon signed-rank, BH-FDR | Ketamine, treatment: PrL-LFP vs PFC-EEG [+0.008, +0.117], vs CB-EEG [+0.007, +0.088] |
| ι | Not assumed | Friedman test | Kendall's W = 0.19 |
| κ | Not assumed | Friedman test | Kendall's W = 0.69 |
| λ | Not assumed | Post-hoc Wilcoxon signed-rank, BH-FDR | Propofol, treatment: PrL-LFP vs PFC-EEG [−0.038, −0.004], vs CB-EEG [−0.062, −0.021] |
| ***ν*** | Not assumed | Page's L trend test | L = 168, Z = 2.55, one-sided p = 0.007 |
| ξ | Not assumed | Page's L trend test | L = 165, Z = 2.12, one-sided p = 0.017 |
| *π* | Not assumed | Friedman test | Kendall's W = 0.37 |
| σ | N/A | Pearson correlation | r = 0.998, 95% CI: [0.996, 0.999] |

### High-dose dexmedetomidine significantly enhanced electrophysiology-calcium coherence

We analyzed *n* = *6* subjects receiving high-dose dexmedetomidine (4.5 μg/kg/min; 10-minute infusion). Delta-band LFP power increased significantly from control (27.40 ± 1.28 dB; 95% bootstrap CI [26.36, 28.19]) to treatment (34.97 ± 2.27 dB; 95% bootstrap CI [33.36, 36.58]; Wilcoxon signed-rank, *p* = 0.031^a^, Cohen’s *d* = 4.74). Normalized population calcium fluorescence signal power also increased from control (−20.20 ± 3.69 dB; 95% bootstrap CI [−23.12, −17.75]) to treatment (−14.32 ± 6.34 dB; 95% bootstrap CI [−19.34, −9.94]; *p* = 0.031^b^, Cohen’s *d* = 1.43).

LFP-calcium band-averaged delta-wave coherence increased substantially from control (0.025 ± 0.019) to treatment (0.225 ± 0.142), representing a 9-fold increase that was statistically significant (*p* = 0.031^c^, Cohen’s *d* = 1.45). Peak cross-correlation magnitude increased from control (*r* = 0.096 ± 0.050) to treatment (*r* = 0.363 ± 0.184; *p* = 0.031^d^, Cohen’s *d* = 1.37). Notably, the instantaneous Pearson correlation between z-scored LFP and calcium signals shifted from negative during control (*r* = −0.113, 95% CI [−0.190, −0.036]) to positive during treatment (*r* = 0.148, 95% CI [0.024, 0.295]). This polarity reversal was statistically significant (*p* = 0.031^e^, Cohen’s *d* = 2.45). The lag at peak cross-correlation decreased numerically from 0.84 ± 1.91 s during control to 0.11 ± 0.08 s during treatment, though this change did not reach statistical significance. These findings are illustrated in Figure 2 (representative subject) and Figure 6 (group-level coherogram analysis).

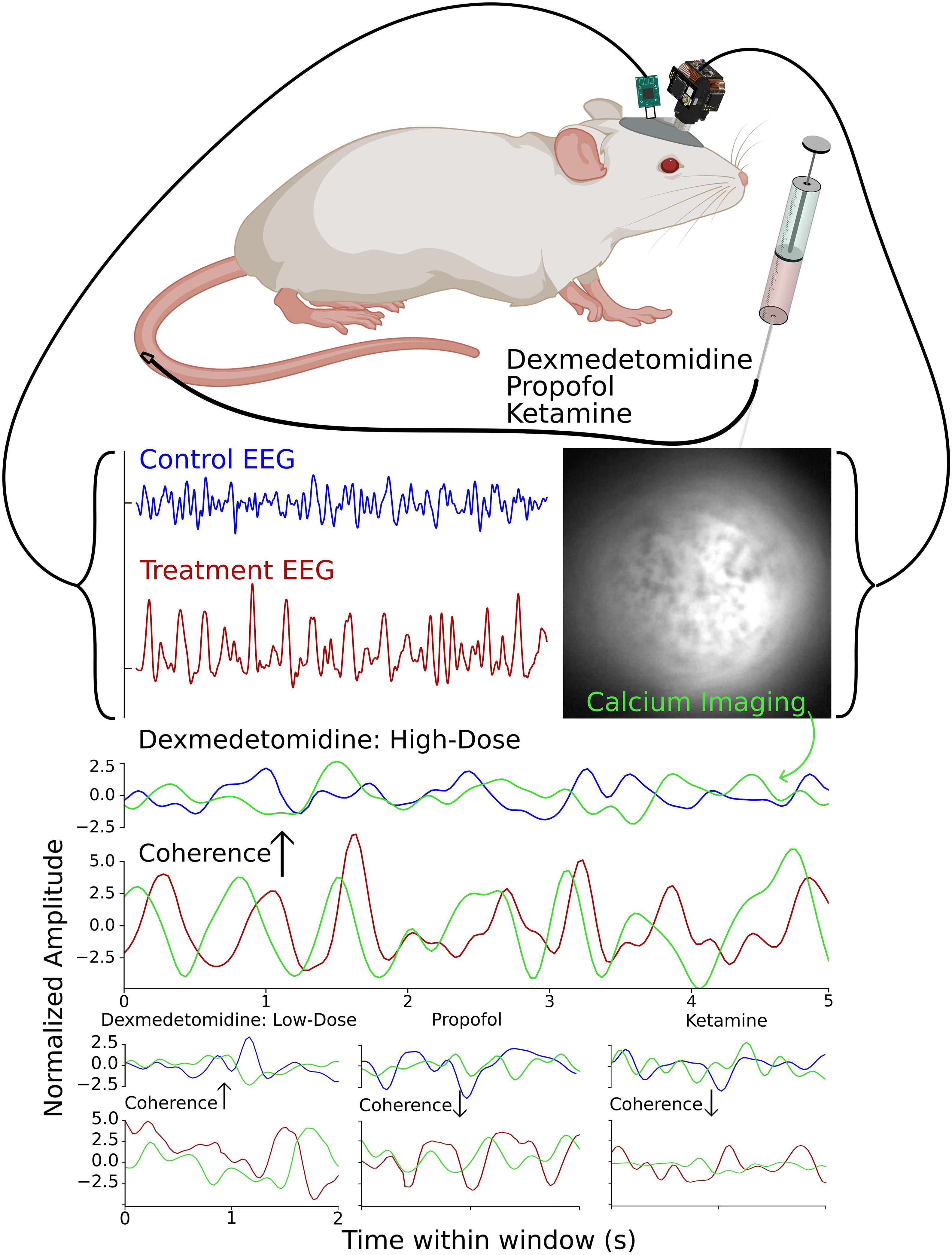

**Figure 1.**
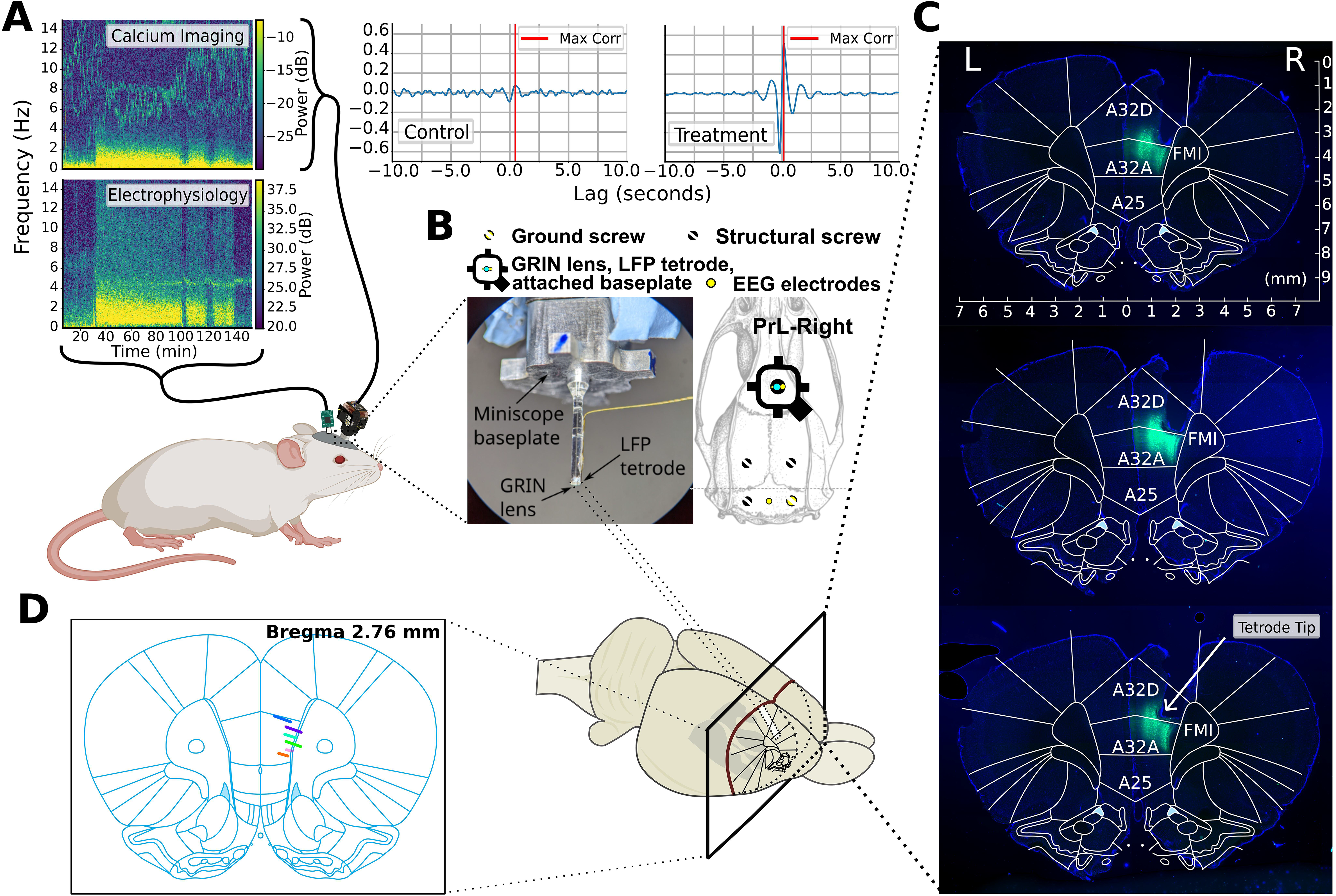
Methodological approach for simultaneous electrophysiology and calcium imaging under anesthesia. ***A*,** Illustrative demonstration of derived outputs: electrophysiology and calcium-imaging spectrograms, and cross-correlation functions, which were used for subsequent statistical analyses. ***B*,** EEG electrodes were implanted in the prefrontal cortex (PFC), parietal cortex (PC), and cerebellum (CB) of Sprague Dawley rats (right). Gradient-index (GRIN) lens with a tetrode epoxied to the side of the lens facing medially was implanted in the right PrL (left). ***C*,** Example of histology from one rat showing the location of GCaMP expression and lens implantation. A small round area at the bottom-left corner of the lens hole marks where the tetrode tip was (arrow, bottom slice). ***D***, Summary of the locations of the ventral aspect of the GRIN lenses across subjects in one coronal slice of the atlas. Figure 1-1 quantifies the exact lens placement across bregma samples for each of the subjects. **Abbreviations:** LFP, local field potential; PFC, prefrontal cortex; PC, parietal cortex; CB, cerebellum; PrL, right prelimbic cortex

**Figure 2.**
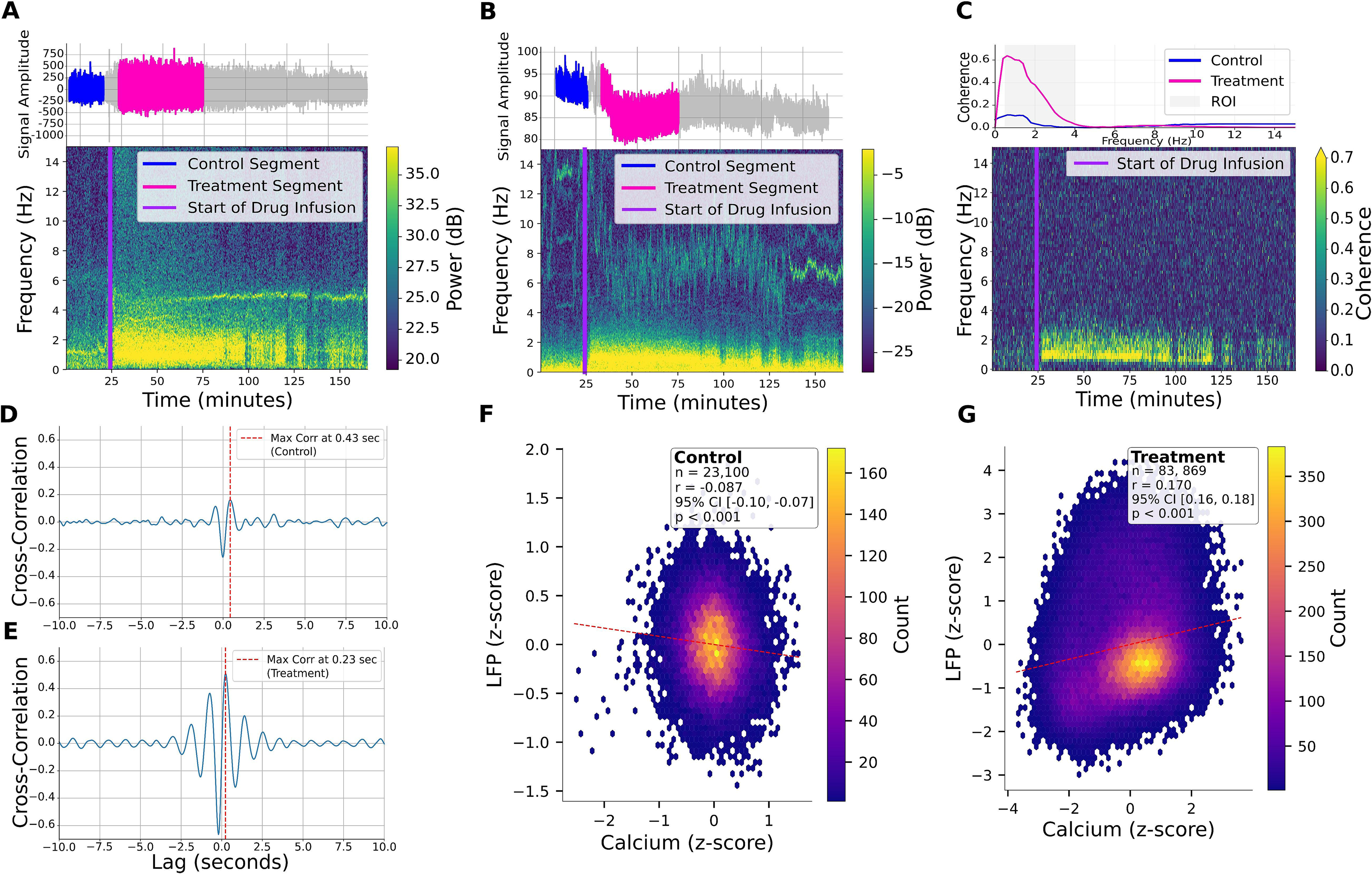
Multimodal analysis of electrophysiology–calcium coupling under high-dose dexmedetomidine (4.5 μg/kg/min; 10-minute infusion). ***A*,** Top: PrL LFP signal trace with control (pre-drug baseline; blue) and treatment (drug infusion; magenta) segments overlaid on full recording (grey). Bottom: PrL LFP spectrogram (0-15 Hz) referenced to cerebellar EEG; vertical purple line indicates drug infusion onset. ***B*,** Top: Calcium signal trace with control and treatment segments highlighted as in Panel A. Bottom: Calcium spectrogram showing delta-band power over time. ***C*,** Top: Frequency coherence between LFP and calcium signals (0-15 Hz) with control (blue) and treatment (magenta) traces; shaded region denotes ROI (0.5-4.0 Hz). Bottom: Coherogram showing time-frequency coherence (0-0.7 magnitude scale). ***D*,** Cross-correlation function between LFP and calcium signals during control period; vertical dashed line indicates lag at maximum correlation. ***E*,** Cross-correlation function during treatment period, formatted as in Panel D. ***F*,** Hexbin density plot of z-scored LFP amplitude vs. z-scored calcium fluorescence during control period. Linear regression fit shown; statistics include autocorrelation-corrected effective sample size (n), Pearson r, 95% CI, and p-value. ***G*,** Hexbin density plot for treatment period, formatted as in Panel F. Statistical comparisons between control and treatment periods were performed using Wilcoxon signed-rank tests with autocorrelation-corrected effective sample sizes. Data are shown as representative traces, spectrograms, and density plots from a single subject. **Abbreviations:** EEG, electroencephalogram; LFP, local field potential; PrL, prelimbic cortex; ROI, region of interest.

### Low-dose dexmedetomidine produced dose-dependent effects on coherence

In order to see if the correlation between the LFP and normalized population calcium fluorescence was dose dependent, we analyzed *n* = *6* subjects receiving low-dose dexmedetomidine (0.3 μg/kg/min; 45-minute infusion). Delta-band LFP power increased significantly from control (27.94 ± 0.91 dB; 95% bootstrap CI [27.27, 28.62]) to treatment (31.58 ± 1.83 dB; 95% bootstrap CI [30.10, 32.68]; *p* = 0.031^f^, Cohen’s *d* = 1.84). Calcium power increased numerically from control (−19.25 ± 1.39 dB; 95% bootstrap CI [−20.27, −18.28]) to treatment (−15.98 ± 5.38 dB; 95% bootstrap CI [−19.51, −12.25]), but this difference did not reach statistical significance (*p* = 0.156^g^, Cohen’s *d* = 0.75).

LFP-calcium band-averaged delta-wave coherence increased from control (0.032 ± 0.019) to treatment (0.141 ± 0.102), representing a 4.4-fold increase that was statistically significant (*p* = 0.031^h^, Cohen’s *d* = 1.22). Peak cross-correlation increased from control (*r* = 0.093 ± 0.044) to treatment (*r* = 0.228 ± 0.101; *p*= 0.031^i^, Cohen’s *d* = 1.35). Unlike high-dose dexmedetomidine, the Pearson correlation remained negative during both control (*r* = −0.130, 95% CI [−0.210, −0.046]) and treatment (*r* = −0.035, 95% CI [−0.135, 0.086]), though the magnitude was attenuated. This change did not reach statistical significance (*p* = 0.219^j^, Cohen’s *d* = 0.66). These results, illustrated in Figure 3 (representative subject) and Figure 7 (group-level coherogram), suggest a dose-dependent relationship between dexmedetomidine and electrophysiology-calcium coupling.

**Figure 3.**
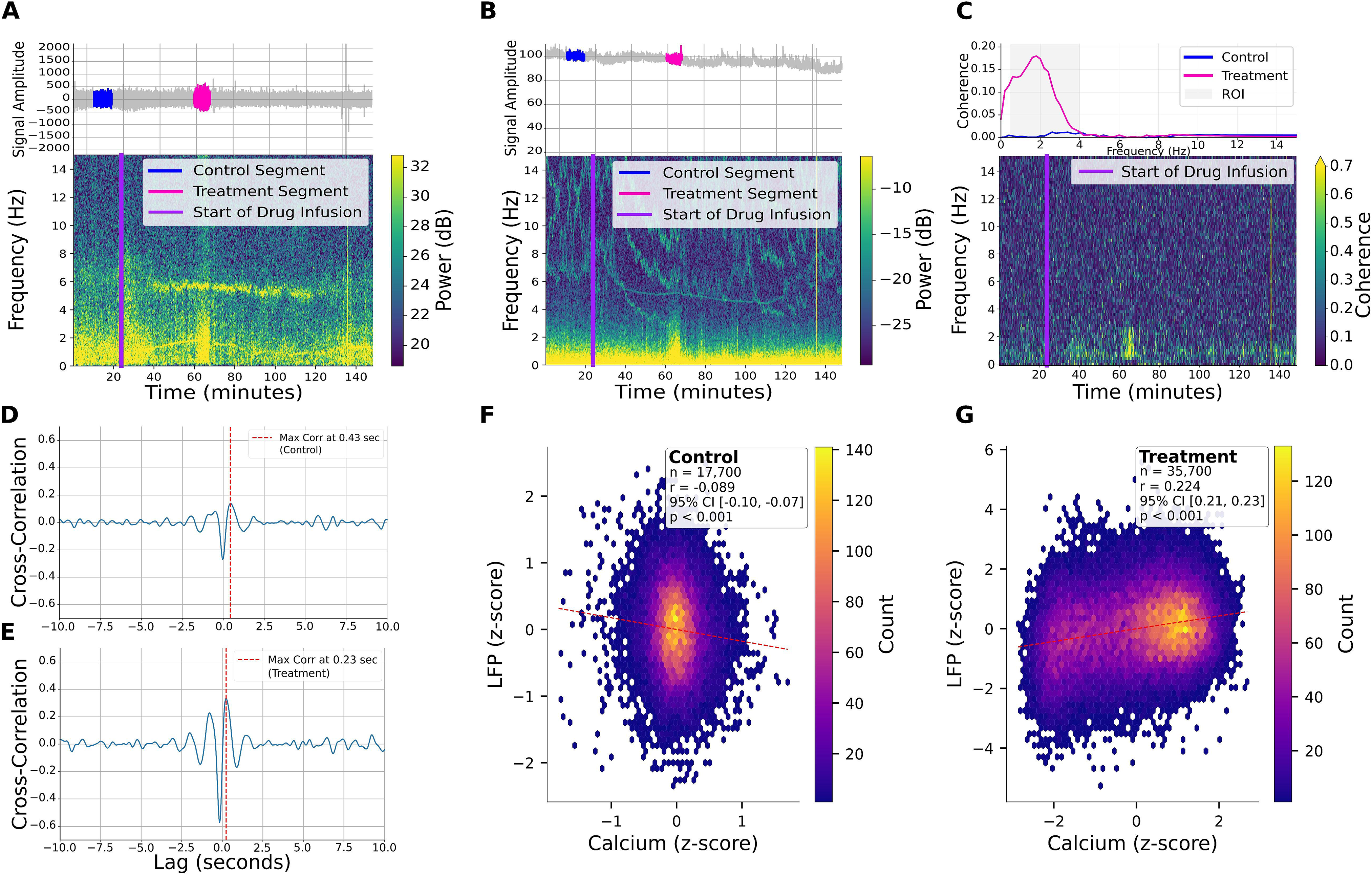
Multimodal analysis of electrophysiology–calcium coupling under low-dose dexmedetomidine (0.3 μg/kg/min; 45-minute infusion). ***A–G*,** Panels formatted as in Figure 2, showing LFP and calcium traces, spectrograms, coherence, cross-correlation functions, and hexbin density plots for control and treatment periods. Control traces in blue and treatment traces in magenta. ROI for coherence: 0.5–4.0 Hz. Statistical comparisons performed using Wilcoxon signed-rank tests with autocorrelation-corrected effective sample sizes. Data are shown as representative traces and analyses from a single subject. **Abbreviations:** EEG, electroencephalogram; LFP, local field potential; PrL, prelimbic cortex; ROI, region of interest.

### Ketamine produced comparatively weak and variable electrophysiology-calcium coupling

We analyzed *n* = *6* subjects receiving ketamine (2 mg/kg/min; 30-minute infusion). Delta-band LFP power increased substantially from control (27.63 ± 1.24 dB; 95% bootstrap CI [26.60, 28.44]) to treatment (33.21 ± 0.85 dB; 95% bootstrap CI [32.71, 33.89]; *p* = 0.031^k^, Cohen’s *d* = 4.16). Calcium power showed a numerical increase from control (−19.96 ± 2.99 dB; 95% bootstrap CI [−22.41, −18.21]) to treatment (−18.77 ± 4.30 dB; 95% bootstrap CI [−21.68, −15.44]), but this difference was not statistically significant (*p* = 0.688^l^, Cohen’s *d* = 0.33).

LFP-calcium band-averaged delta-wave coherence increased numerically from control (0.034 ± 0.031) to treatment (0.084 ± 0.094), but this 2.47-fold increase did not reach statistical significance (*p* = 0.438^m^, Cohen’s *d* = 0.49). Peak cross-correlation showed a similar pattern, with a non-significant increase from control (*r* = 0.106 ± 0.068) to treatment (*r* = 0.159 ± 0.107; *p* = 0.438^n^, Cohen’s *d* = 0.39). The Pearson correlation shifted from negative during control (*r* = −0.137, 95% CI [−0.242, −0.041]) toward positive during treatment (*r* = 0.038, 95% CI [−0.071, 0.146]), producing a numerical increase that did not reach statistical significance (*p* = 0.062^o^, Cohen’s *d* = 1.08). These findings are illustrated in Figure 4 (representative subject) and Figure 8 (group-level coherogram).

**Figure 4.**
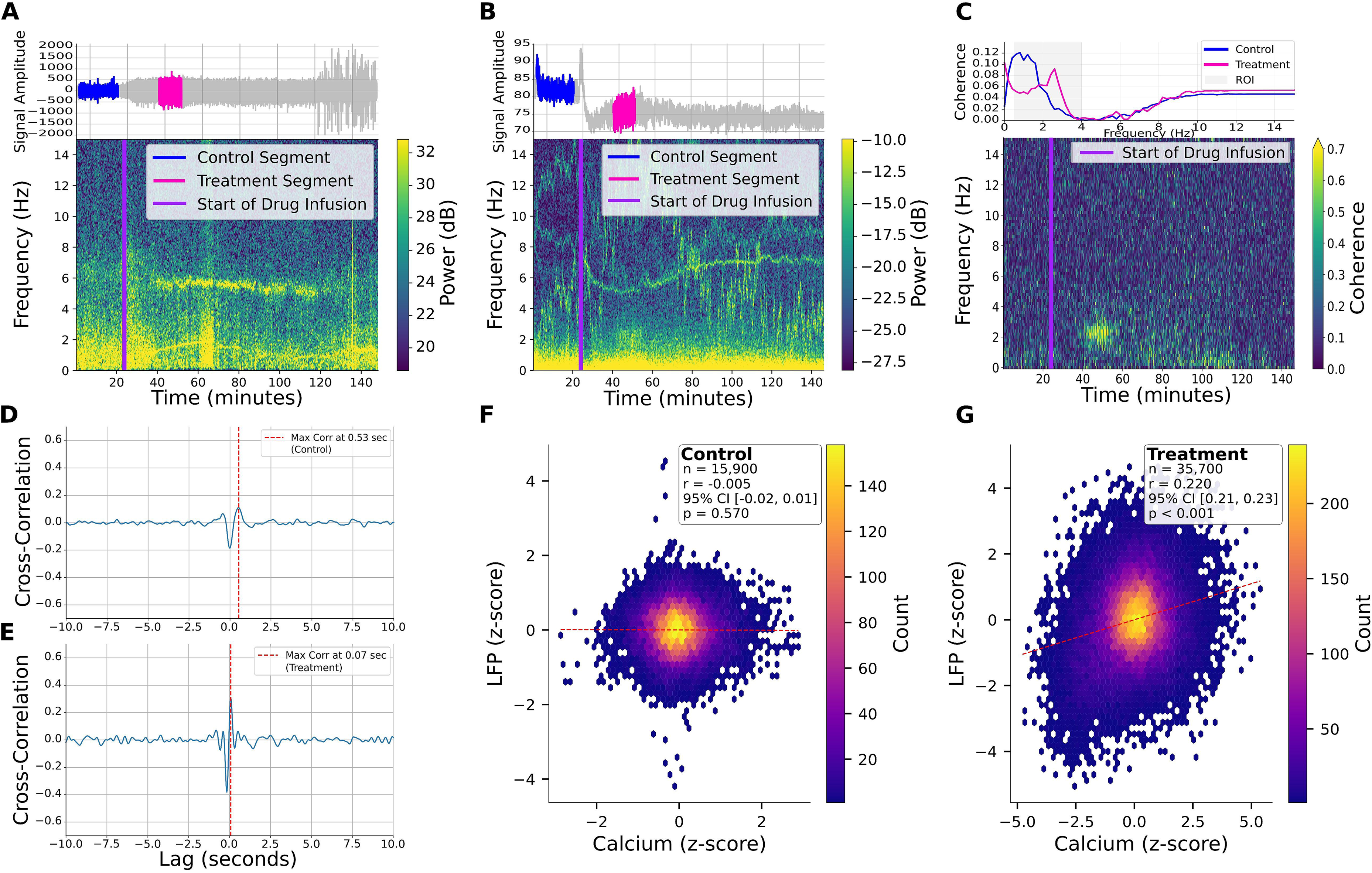
Multimodal analysis of electrophysiology–calcium coupling under ketamine (2 mg/kg/min; 30-minute infusion). ***A–G*,** Panels formatted as in Figure 2. Control traces in blue and treatment traces in magenta. ROI for coherence: 0.5–4.0 Hz. Statistical comparisons performed using Wilcoxon signed-rank tests with autocorrelation-corrected effective sample sizes. Data are shown as representative traces and analyses from a single subject. **Abbreviations:** EEG, electroencephalogram; LFP, local field potential; PrL, prelimbic cortex; ROI, region of interest.

### Propofol produced modest but variable increases in electrophysiology-calcium coherence

We analyzed *n* = *6* subjects receiving propofol (0.8 mg/kg/min; 40-minute infusion). Delta-band LFP power increased significantly from control (27.50 ± 0.86 dB; 95% bootstrap CI [26.81, 28.03]) to treatment (33.48 ± 1.80 dB; 95% bootstrap CI [32.16, 34.82]; *p* = 0.031^p^, Cohen’s *d* = 3.93). Calcium power increased numerically from control (−18.08 ± 1.16 dB; 95% bootstrap CI [−18.88, −17.19]) to treatment (−15.59 ± 2.05 dB; 95% bootstrap CI [−17.02, −14.03]), producing a numerical increase that did not reach statistical significance (*p* = 0.062^q^, Cohen’s *d* = 1.34).

LFP-calcium band-averaged delta-wave coherence increased numerically from control (0.036 ± 0.023) to treatment (0.081 ± 0.067), representing a 2.25-fold increase that did not reach statistical significance (*p* = 0.094^r^, Cohen’s *d* = 0.78). Peak cross-correlation showed minimal change from control (*r* = 0.111 ± 0.053) to treatment (*r* = 0.150 ± 0.084; *p* = 0.312^s^, Cohen’s *d* = 0.56). The Pearson correlation remained negative during both control (*r* = −0.143, 95% CI [−0.238, −0.045]) and treatment (*r* = −0.002, 95% CI [−0.060, 0.052]), with the change not reaching statistical significance (*p* = 0.156^t^, Cohen’s *d* = 0.89). These findings are illustrated in Figure 5 (representative subject) and Figure 9 (group-level coherogram).

**Figure 5.**
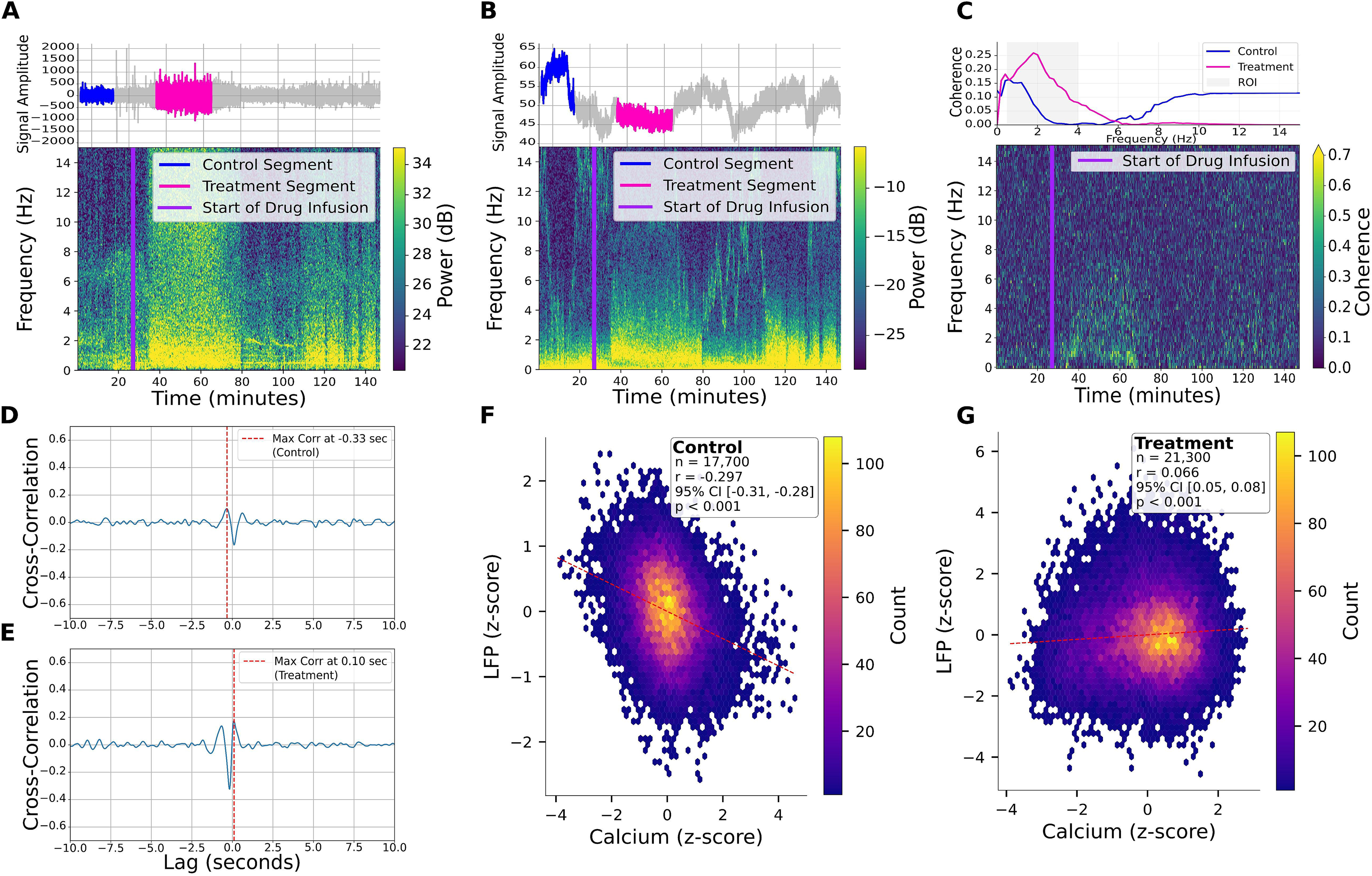
Multimodal analysis of electrophysiology–calcium coupling under propofol (0.8 mg/kg/min; 40-minute infusion). ***A–G*,** Panels formatted as in Figure 2. Control traces in blue and treatment traces in magenta. ROI for coherence: 0.5–4.0 Hz. Statistical comparisons performed using Wilcoxon signed-rank tests with autocorrelation-corrected effective sample sizes. Data are shown as representative traces and analyses from a single subject. **Abbreviations:** EEG, electroencephalogram; LFP, local field potential; PrL, prelimbic cortex; ROI, region of interest.

**Figure 6.**
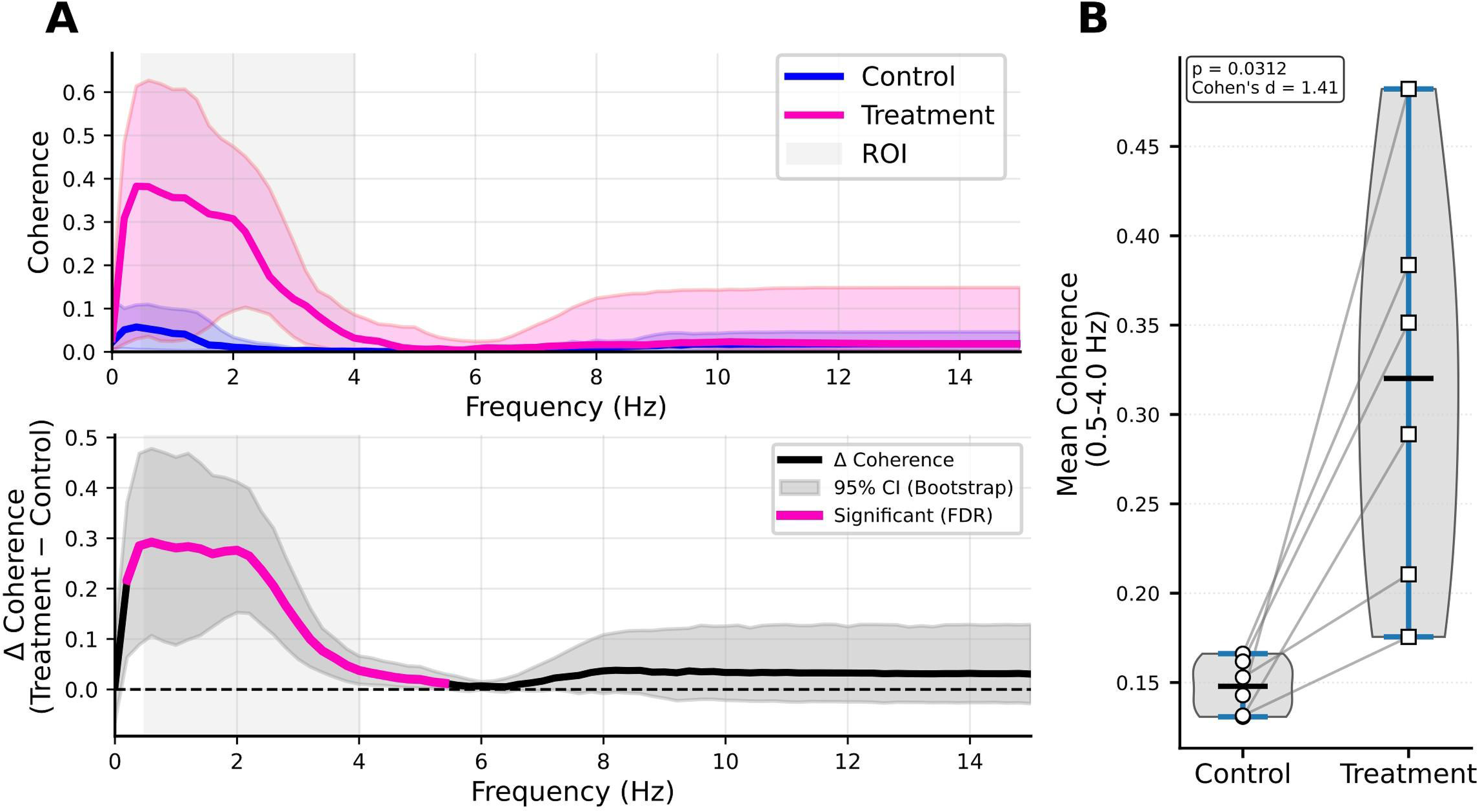
Group-level coherence differences between the PrL LFP and normalized mean calcium activity during high-dose dexmedetomidine (4.5 μg/kg/min) anesthesia. ***A (upper)***, Median bootstrapped frequency-coherence plots between LFP and calcium signals across 0-15 Hz. Data was analyzed using 5,000 bootstrap iterations with replacement. Control (solid blue line) and treatment (solid magenta line) are shown with 95% confidence intervals. Light grey shading indicates the region of interest (ROI; 0.5–4.0 Hz). Both electrophysiological and calcium signals were bandpass filtered (0.5–4.0 Hz, 2nd-order Butterworth) prior to coherence estimation using the multitaper method (5-s windows, 50% overlap, time–bandwidth product NW = 3, K = 5 tapers). ***A (lower)***, Median bootstrapped paired difference in coherence (treatment minus control) across 0–15 Hz. Frequencies surviving Benjamini-Hochberg correction (q = 0.05) are indicated (magenta). ***B***, Plot of mean coherence values averaged across time and frequency within the 0.5–4.0 Hz ROI. Individual subject data are overlaid as points connected by grey lines. Horizontal black lines indicate median values. Band-averaged delta-wave coherence increased during treatment by 0.206 relative to control. Statistical comparison used paired Wilcoxon signed-rank test: p = 0.031, Cohen’s d = 1.41. Data are shown as median ± 95% CI (A) or as plots depicting median with 25–75% quartile range and minimum/maximum values (B), with individual subject data overlaid. **Abbreviations**: LFP, local field potential; PrL, prelimbic cortex; ROI, region of interest; CI, confidence interval.

**Figure 7.**
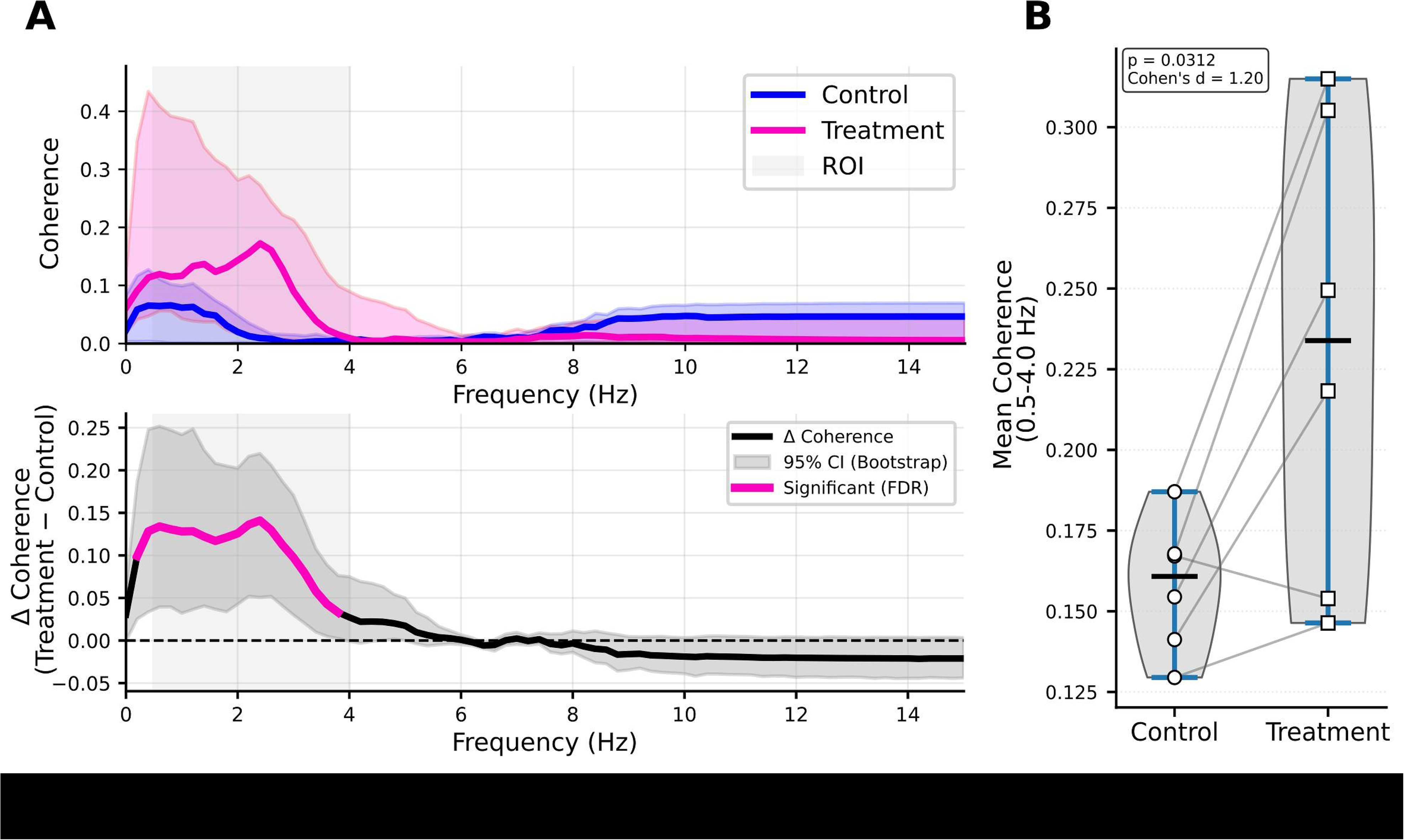
Group-level coherence differences between the PrL LFP and normalized mean calcium activity during low-dose dexmedetomidine (0.3 μg/kg/min) anesthesia. ***A (upper)***, Median bootstrapped frequency–coherence plots between PrL LFP and calcium signals across 0-15 Hz. Data was analyzed using 5,000 bootstrap iterations with replacement. Control (solid blue line) and treatment (solid magenta line) are shown with 95% confidence intervals. Light grey shading indicates the region of interest (ROI; 0.5–4.0 Hz). Both electrophysiological and calcium signals were bandpass filtered (0.5–4.0 Hz, 2nd-order Butterworth) prior to coherence estimation using the multitaper method (5-s windows, 50% overlap, time–bandwidth product NW = 3, K = 5 tapers). ***A (lower)***, Median bootstrapped paired difference in coherence (treatment minus control) across 0-15 Hz. Frequencies surviving Benjamini-Hochberg correction (q = 0.05) are indicated (magenta). ***B***, Plot of mean coherence values averaged across time and frequency within the 0.5-4.0 Hz ROI. Individual subject data are overlaid as points connected by grey lines. Horizontal black lines indicate median values. Band-averaged delta-wave coherence increased by 0.095 relative to control. Statistical comparison used paired Wilcoxon signed-rank test: p = 0.031, Cohen’s d = 1.20. Data are shown as median ± 95% CI (A) or as plots depicting median with 25–75% quartile range and minimum/maximum values (B), with individual subject data overlaid. **Abbreviations:** LFP, local field potential; PrL, prelimbic cortex; CB, cerebellum; ROI, region of interest; CI, confidence interval.

**Figure 8.**
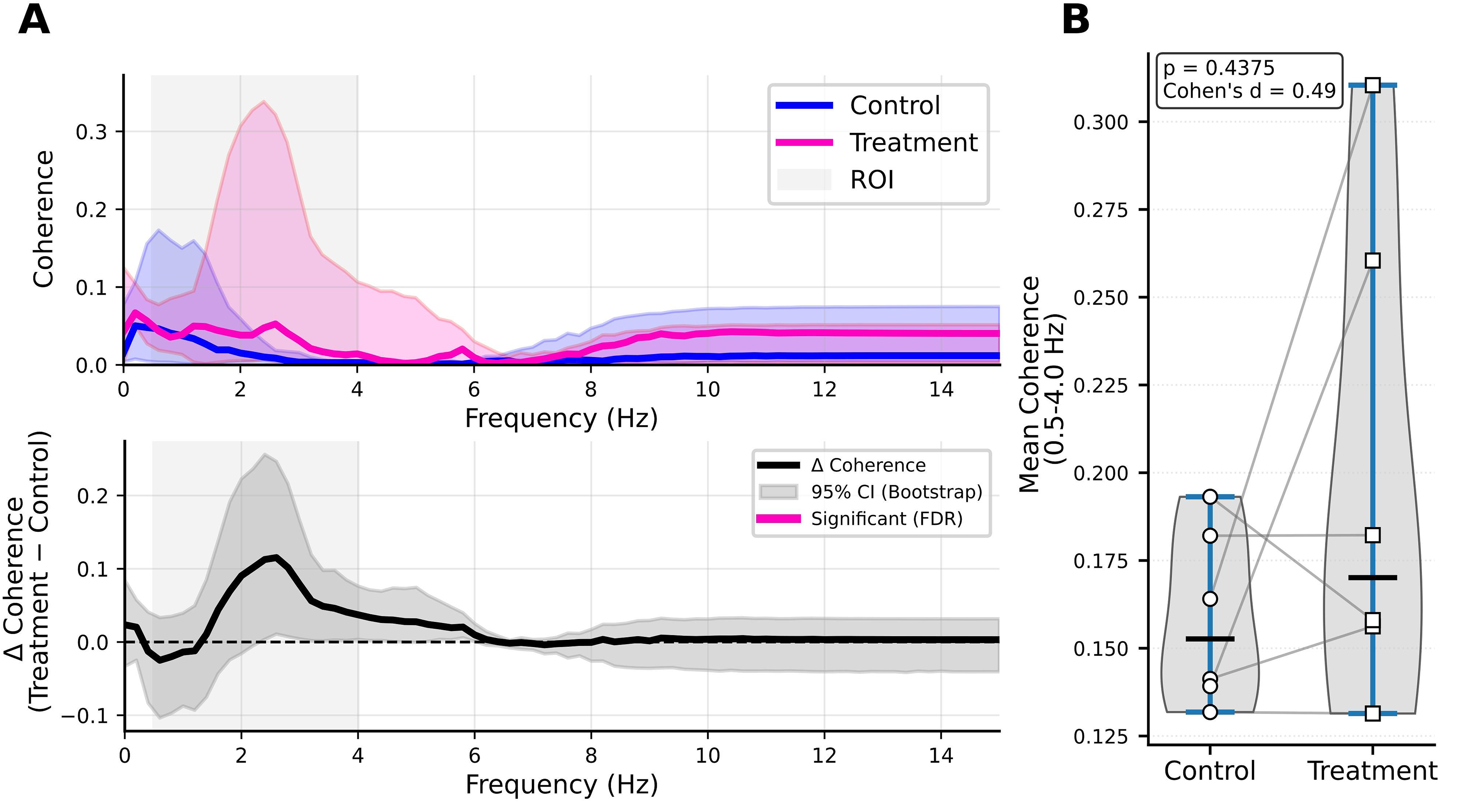
Group-level coherence differences between the PrL LFP and normalized mean calcium activity during ketamine (2 mg/kg/min) anesthesia. ***A (upper)***, Median bootstrapped frequency-coherence plots between PrL LFP and calcium signals across 0-15 Hz. Data was analyzed using 5,000 bootstrap iterations with replacement. Control (solid blue line) and treatment (solid magenta line) are shown with 95% confidence intervals. Light grey shading indicates the region of interest (ROI; 0.5–4.0 Hz). Both electrophysiological and calcium signals were bandpass filtered (0.5–4.0 Hz, 2nd-order Butterworth) prior to coherence estimation using the multitaper method (5-s windows, 50% overlap, time–bandwidth product NW = 3, K = 5 tapers). ***A (lower)***, Median bootstrapped paired difference in coherence (treatment minus control) across 0-15 Hz. Frequencies surviving Benjamini-Hochberg correction (q = 0.05) are indicated (magenta). ***B***, Plot of mean coherence values averaged across time and frequency within the 0.5-4.0 Hz ROI. Individual subject data are overlaid as points connected by grey lines. Horizontal black lines indicate median values. Band-averaged delta-wave coherence increased by 0.019 relative to control. Statistical comparison used paired Wilcoxon signed-rank test: p = 0.438, Cohen’s d = 0.49. Data are shown as median ± 95% CI (A) or as plots depicting median with 25–75% quartile range and minimum/maximum values (B), with individual subject data overlaid. **Abbreviations:** LFP, local field potential; PrL, prelimbic cortex; ROI, region of interest; CI, confidence interval.

**Figure 9.**
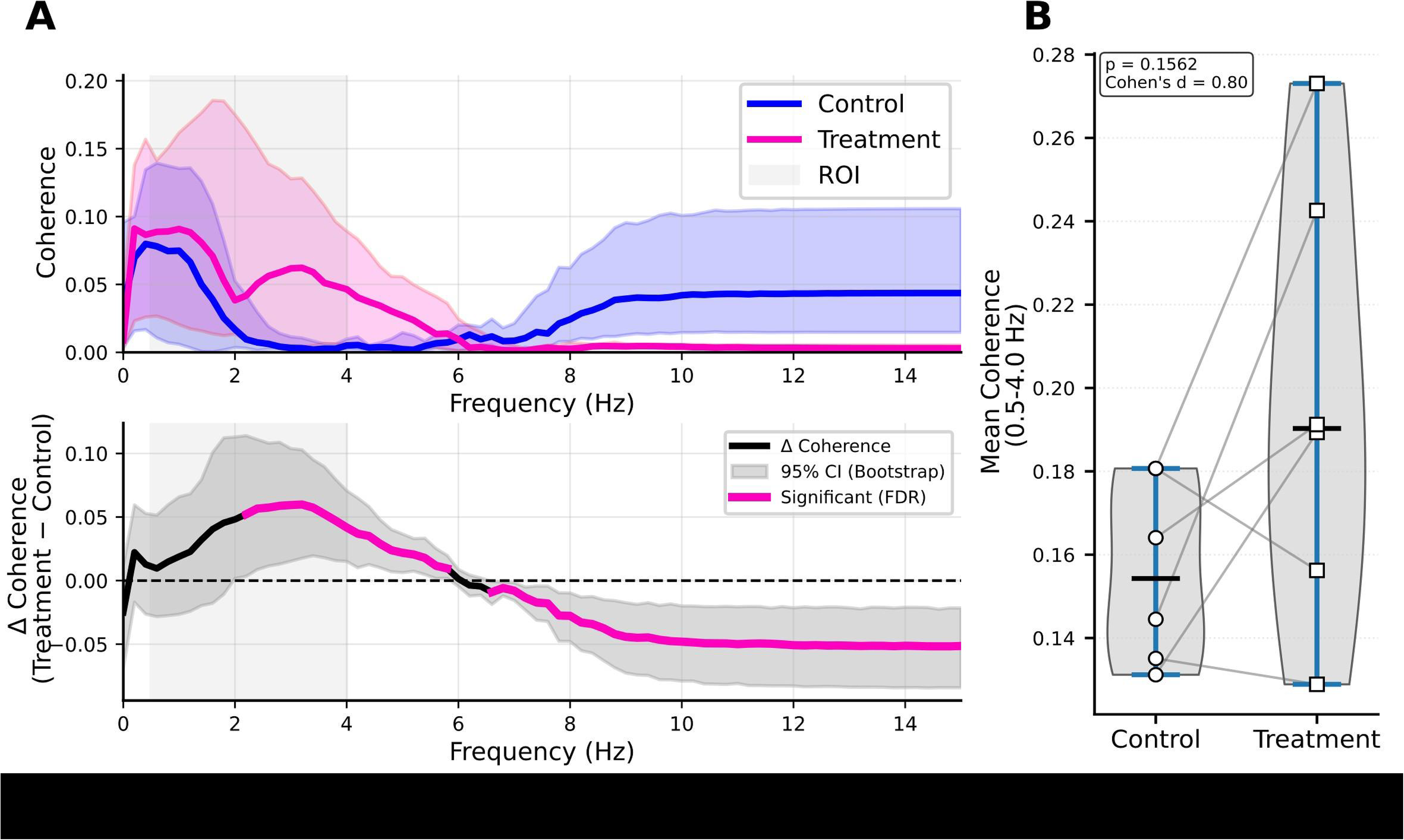
Group-level coherence differences between the PrL LFP and normalized mean calcium activity during propofol (0.8 mg/kg/min) anesthesia. ***A (upper)***, Median bootstrapped frequency–coherence plots between PrL LFP and calcium signals across 0–15 Hz. Data was analyzed using 5,000 bootstrap iterations with replacement. Control (solid blue line) and treatment (solid magenta line) are shown with 95% confidence intervals. Light grey shading indicates the region of interest (ROI; 0.5–4.0 Hz). Both electrophysiological and calcium signals were bandpass filtered (0.5–4.0 Hz, 2nd-order Butterworth) prior to coherence estimation using the multitaper method (5-s windows, 50% overlap, time–bandwidth product NW = 3, K = 5 tapers). ***A (lower)***, Median bootstrapped paired difference in coherence (treatment minus control) across 0–15 Hz. Frequencies surviving Benjamini-Hochberg correction (q = 0.05) are indicated (magenta). ***B***, Plot of mean coherence values averaged across time and frequency within the 0.5–4.0 Hz ROI. Individual subject data are overlaid as points connected by grey lines. Horizontal black lines indicate median values. Band-averaged delta-wave coherence increased by 0.033 relative to control. Statistical comparison used paired Wilcoxon signed-rank test: p = 0.156, Cohen’s d = 0.81. Data are shown as median ± 95% CI (A) or as plots depicting median with 25–75% quartile range and minimum/maximum values (B), with individual subject data overlaid. **Abbreviations:** LFP, local field potential; PrL, prelimbic cortex; ROI, region of interest; CI, confidence interval.

**Figure 10.**
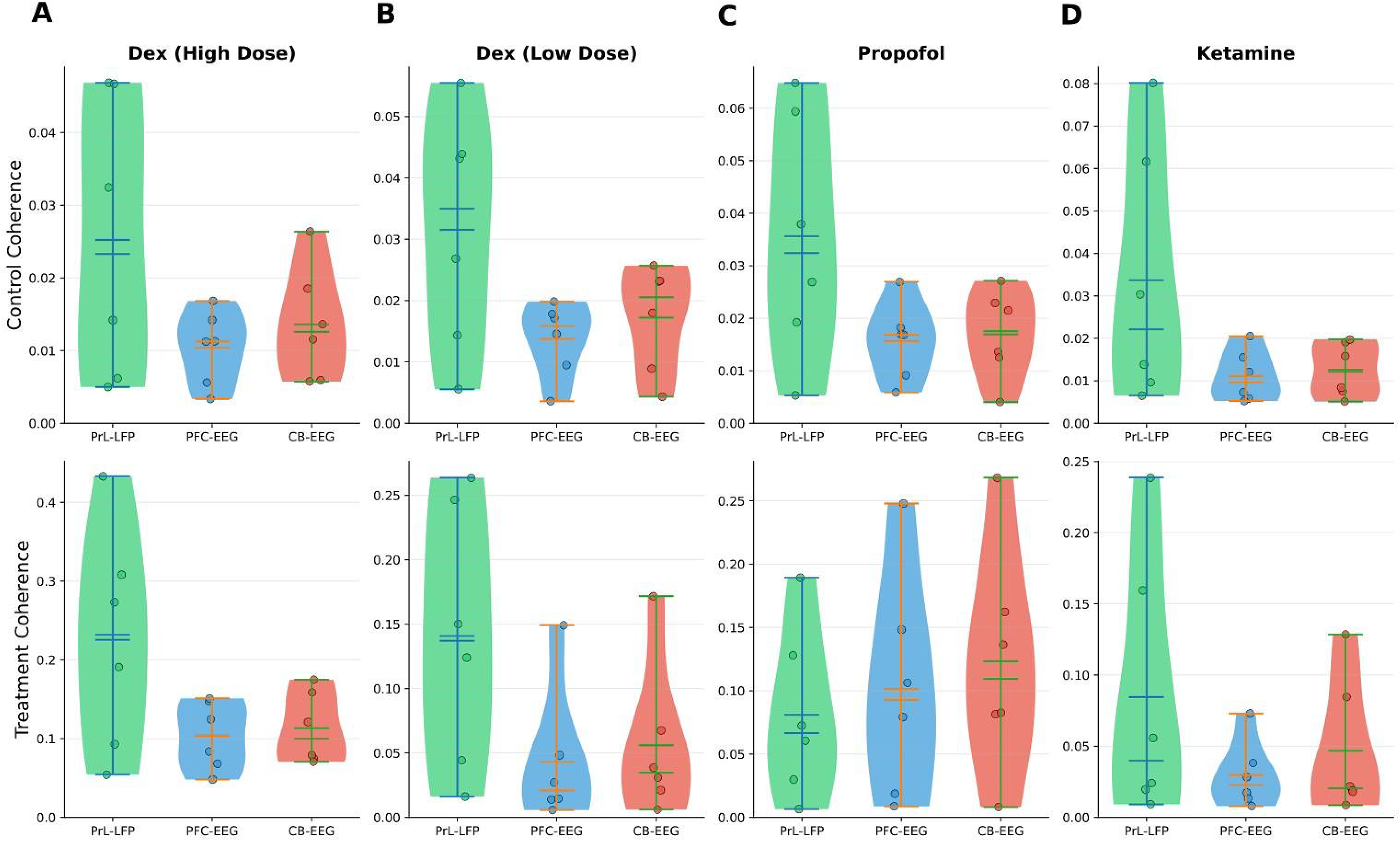
Comparison of calcium–electrophysiology coherence across multiple channel configurations. Plots display coherence between normalized mean calcium fluorescence signals recorded from the PrL via GRIN lens and electrophysiological signals recorded at three channel configurations: PrL-LFP (PrL tetrode referenced to CB surface electrode; closest to calcium recording site), PFC-EEG (PFC surface electrode referenced to CB surface electrode; dorsal to calcium recording site), and CB-EEG (CB surface electrode referenced to PC surface electrode; dorsal and posterior to calcium recording site). Individual subject data are overlaid on plots. Top subplots show control epoch coherence, and bottom subplots show treatment epoch coherence. ***A–D*,** Coherence results under dexmedetomidine (high-dose: 4.5 μg/kg/min; and low-dose: 0.3 μg/kg/min), propofol (0.8 mg/kg/min), and ketamine (2 mg/kg/min). PrL-LFP generally exhibited the highest coherence relative to surface channels. Statistical comparisons were performed using Friedman tests and Wilcoxon signed-rank tests, as described in Results. Coherence was computed in the 0.5–4 Hz frequency band using Welch’s method. Data are shown as plots with overlaid individual subject points from *n* = *6* subjects per condition. **Abbreviations:** CB, cerebellum; PFC, prefrontal cortex; PrL, prelimbic cortex; PrL-LFP, prelimbic cortex tetrode referenced to cerebellum surface electrode; PFC-EEG, prefrontal cortex surface electrode referenced to cerebellum surface electrode; CB-EEG, cerebellum surface electrode referenced to parietal cortex surface electrode.

**Figure 1-1.**
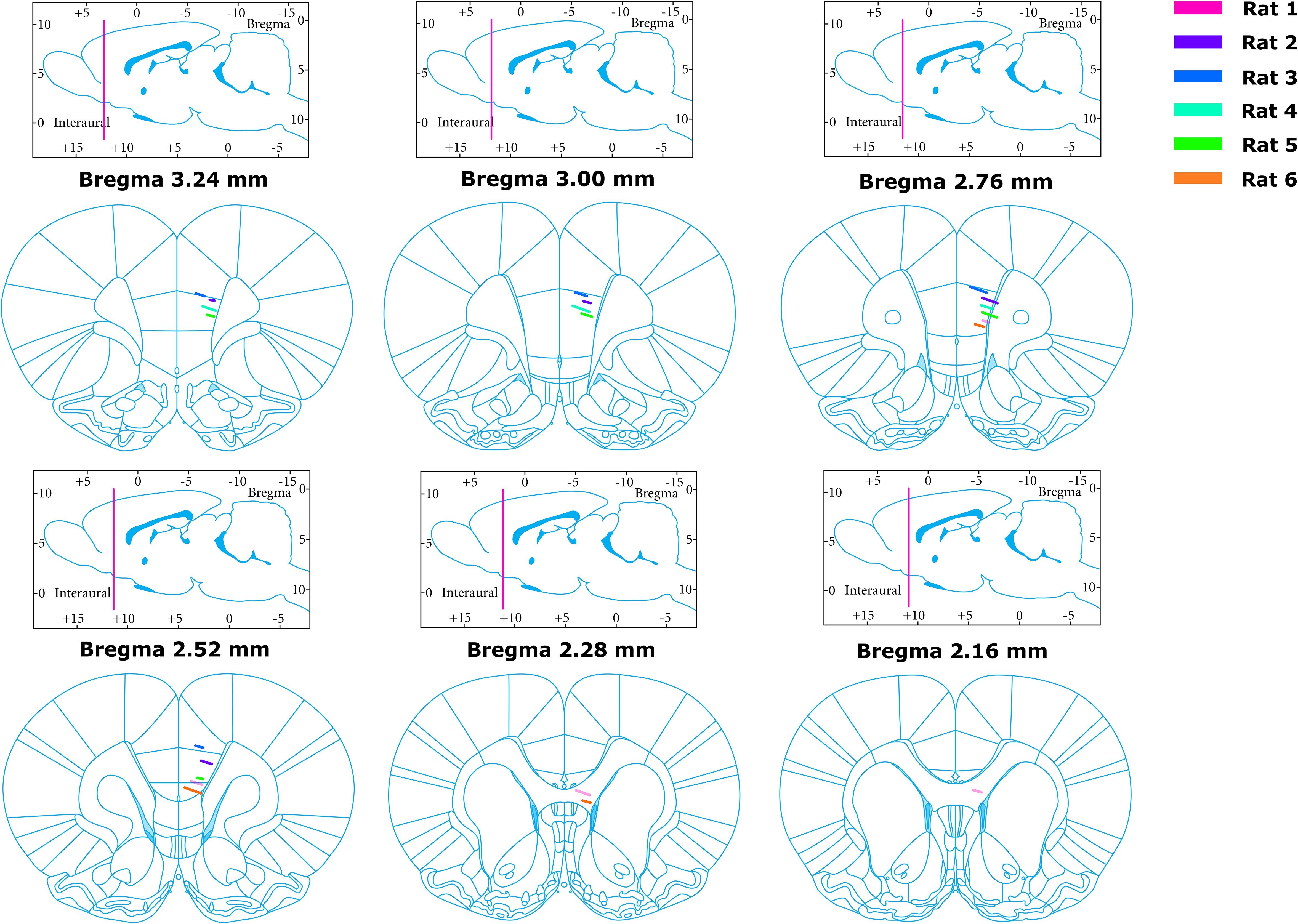
Lines marking the location of the ventral aspect of the GRIN lens, drawn on an atlas, of each of the 6 (3:3/male:female) rats used in this study. Each color indicates a different subject.

### Group-level coherogram analysis confirmed drug-specific effects

Time-frequency coherence was computed for each subject using the multitaper method and aggregated at the group level using 5,000 bootstrap iterations. High-dose dexmedetomidine produced a significant increase in mean coherence within the 0.5–4.0 Hz region of interest (ROI): median coherence increased from 0.016 (IQR: 0.004, 0.035) during control to 0.222 (IQR: 0.105, 0.304) during treatment, an increase of 0.206 that was statistically significant (p = 0.031^u^, Cohen’s d = 1.41; Figure 6).

Low-dose dexmedetomidine also produced a significant increase in coherence: median coherence increased from 0.026 (IQR: 0.009, 0.037) during control to 0.120 (IQR: 0.056, 0.205) during treatment, an increase of 0.095 that reached statistical significance (p = 0.031^v^, Cohen’s d = 1.20; Figure 7). Ketamine produced a non-significant increase in coherence: median increased from 0.016 (IQR: 0.005, 0.046) to 0.034 (IQR: 0.016, 0.121), an increase of 0.018 that did not reach statistical significance (p = 0.438 ^w^, Cohen’s d = 0.49; Figure 8). Propofol produced a non-significant increase: median increased from 0.027 (IQR: 0.009, 0.050) to 0.060 (IQR: 0.036, 0.102), an increase of 0.033 that did not reach statistical significance (p = 0.156^x^, Cohen’s d = 0.81; Figure 9).

### Spatial dependence of calcium–electrophysiology coupling

To assess whether calcium–electrophysiology coupling was spatially localized to the imaging site, treatment-epoch coherence was compared across three channel configurations ordered by proximity to the GRIN lens in the PrL: PrL-LFP (closest), PFC-EEG (surface), and CB-EEG (distal). Between-channel differences within each epoch were evaluated with Friedman tests. PrL-LFP was compared with each remaining channel using Wilcoxon signed-rank tests, BH-FDR corrected across the two contrasts. Confidence intervals are percentile bootstrap intervals of the paired mean difference.

Under high-dose dexmedetomidine, treatment-epoch coherence was numerically largest at the local site (PrL-LFP 0.225, PFC-EEG 0.104, CB-EEG 0.113). The between-channel effect was significant during the control epoch (χ²(2) = 6.33, p = 0.042^y^) but not during treatment (χ²(2) = 4.33, p = 0.115^z^); post-hoc control-epoch contrasts (PrL-LFP vs PFC-EEG, p = 0.062; PrL-LFP vs CB-EEG, p = 0.312)^α^. Coherence was therefore descriptively greatest at PrL-LFP, but the channel difference was not statistically resolved.

Under low-dose dexmedetomidine, the between-channel effect was significant in both epochs (control χ²(2) = 9.33, p = 0.009^β^; treatment χ²(2) = 10.33, p = 0.006^γ^). PrL-LFP coherence was significantly greater than both other channels during the control epoch (p = 0.031^δ^); during treatment the same contrasts were directionally consistent but did not survive correction (PrL-LFP vs PFC-EEG, p = 0.062; PrL-LFP vs CB-EEG, p = 0.095)^ε^.

Under ketamine, the between-channel effect was non-significant at baseline (χ²(2) = 5.33, p = 0.069**^ζ^**) and significant during treatment (χ²(2) = 10.33, p = 0.006^η^). During treatment, PrL-LFP coherence (0.084) was significantly greater than both PFC-EEG (0.030) and CB-EEG (0.047) (FDR-adjusted p = 0.031^θ^), the clearest evidence of locally enhanced coupling.

Under propofol, no between-channel differences were present at baseline (χ²(2) = 2.33, p = 0.316^⍳^), and a significant channel effect emerged during treatment (χ²(2) = 8.33, p = 0.016^κ^). Contrary to the other agents, treatment-epoch coherence was lower at the local site (PrL-LFP 0.081) than at the surface (0.102) and distal (0.123) channels: PrL-LFP was numerically lower than PFC-EEG (difference −0.020, p = 0.094) and noticeably lower than CB-EEG (difference −0.042, p = 0.062^λ^).

Taken together, the spatial analysis indicates that the locus of strongest calcium–electrophysiology coupling is condition-dependent. Coupling was strongest at, or localized to, the PrL-LFP site under low-dose dexmedetomidine (control epoch) and ketamine (treatment epoch); under high-dose dexmedetomidine coherence was descriptively greatest at PrL-LFP, and under propofol the significant channel effect ran in the opposite direction, with surface and distal channels exhibiting greater coherence than the local site. These results caution against treating surface electrophysiology as a uniform proxy for locally recorded calcium signals, and indicate that the spatial structure of calcium–LFP coupling, like its magnitude, is shaped by the anesthetic state.

### Drug-induced coupling changes track across anesthetic condition in a dose-ordered manner

The drug-induced change in calcium–LFP coupling followed the predicted dose order, rising from the non-dexmedetomidine agents through low-dose to high-dose dexmedetomidine (Page’s L trend test, one-sided p = 0.007***^ν^***). Because ketamine and propofol were not ranked relative to one another in advance, the test was repeated under both orderings of these two agents; the trend remained significant in both cases (one-sided p = 0.017^ξ^). High-dose dexmedetomidine showed large effects relative to the non-dexmedetomidine agents (Cohen’s dz = 1.0-1.2), reported here as descriptive effect sizes rather than as hypothesis tests. An undirected test of variation across the four conditions pointed in the same direction but did not reach significance (Friedman test, p = 0.086*^π^*). Substituting the multitaper coherogram values for the Welch values left the result essentially unchanged: the per-session change scores were nearly identical (Pearson r = 0.998^σ^), and the trend test was correspondingly unaffected.

### Exploratory Analyses

The following analyses were not pre-registered and should be considered hypothesis-generating rather than confirmatory.

We observed that the correlation between LFP and calcium signals exhibited a consistent negative value during control periods across all drug conditions (range: -0.113 to -0.143), which shifted toward positive or less negative values during anesthetic administration. This polarity reversal was most pronounced for high-dose dexmedetomidine, which produced a significant shift from negative to positive correlation. Furthermore, cross-correlation analysis revealed a distinct stabilization in the temporal relationship between the two signals. During control periods, the lag at peak cross-correlation was highly variable across subjects (standard deviations ranging from 1.11 s to 2.70 s across conditions). However, during anesthetic administration, these temporal offsets became highly consistent, with variance shrinking dramatically (treatment standard deviations ranging from +0.08 s to +0.53 s). Notably, under dexmedetomidine and propofol, the peak lag stabilized in a positive direction (treatment means ranging from +0.05 to +0.44 s), indicating that bulk calcium fluorescence consistently followed the LFP signals by tens to hundreds of milliseconds. This temporal sequence and reduction in inter-subject variance suggest a much tighter temporal coupling between immediate electrophysiological population states and slower intracellular calcium dynamics under anesthesia.

## DISCUSSION

This study investigated the degree to which normalized population calcium fluorescence signals obtained via single-photon miniscope imaging can serve as proxy for electrophysiological activity (specifically LFP and EEG) under three pharmacologically distinct anesthetic conditions. The central finding is that calcium–electrophysiology coupling is not a fixed property of the recording system or the cortical tissue, but is instead state- and anesthetic-dependent. While overall coupling was modest across conditions, dexmedetomidine produced substantially stronger calcium–LFP coherence than propofol or ketamine.

Importantly, this differential effect was observed using identical rats and hardware, supporting the interpretation that the variation reflects pharmacological and circuit-level differences rather than methodological inconsistency. While the sample size (*n* = *6*) is sufficient to detect large effects (achieving >80% power for Cohen’s *d* ≥ *1*.*45*), the statistical resolution of this cohort size is optimized for primary state-dependent changes. The repeated-measures cohort size is consistent with many invasive calcium imaging studies and appears adequately powered for large within-subject effects. Nonetheless, interpretation of non-significant differences between anesthetic conditions should remain cautious since moderate effects and variance estimates remain less precisely constrained at this sample size.

A key challenge in relating calcium imaging to electrophysiology is that the two modalities capture fundamentally different aspects of neural activity on different timescales. Calcium fluorescence reflects the slow integration of intracellular calcium dynamics driven by action potential firing and synaptic input, filtered through the kinetics of the calcium indicator and the baseline normalization process (Zhang et al., 2023). LFPs and EEG signals, by contrast, reflect the summed transmembrane currents of local neural populations at millisecond resolution (Buzsáki et al., 2012). Therefore, tight correspondence between these signals is not guaranteed and may be expected only under specific conditions in which neural population activity is temporally coherent at timescales accessible to calcium imaging: namely, the sub-delta and delta frequency range (<4 Hz). The weak correlations observed under propofol and ketamine in the present study are therefore biologically interpretable, not merely a reflection of technical limitations. Normalized population calcium fluorescence, as employed here, is well-suited to the question of whether bulk calcium dynamics correspond to field potential measures at slow oscillation frequencies, and the finding of differential coupling across anesthetics constitutes a meaningful characterization of that relationship.

The fact that enhanced coupling occurs under dexmedetomidine provides mechanistic insight into why the relationship between calcium dynamics and field potentials is state-dependent. Dexmedetomidine acts primarily through *α*_2_-adrenergic receptors in the locus coeruleus, reducing noradrenergic tone and promoting synchronized cortical dynamics characterized by stable slow and delta-frequency oscillations (Akeju et al., 2014; Akeju et al., 2016; Weerink et al., 2017). Such conditions favor tighter alignment between intracellular calcium dynamics and population-level field potentials: when slow oscillations are temporally stable, spatially homogeneous, and driven by a coherent noradrenergic withdrawal mechanism, the aggregate calcium signal more faithfully tracks the rhythmic alternation of Up and Down states that gives rise to the LFP slow oscillation. The dose-dependence we observed, with higher-dose dexmedetomidine producing stronger and statistically significant coupling than lower-dose, is consistent with this interpretation, as higher doses produce more robust and stable slow-oscillation activity.

In contrast, propofol and ketamine, which act through GABAergic and NMDA receptor–mediated mechanisms respectively, are known to produce more heterogeneous patterns of cortical activity and network fragmentation despite generating prominent slow-wave EEG signatures (Purdon et al., 2013; Lewis et al., 2012; Sleigh et al., 2019). Under these conditions, normalized population calcium dynamics may reflect local circuit activity that does not align coherently with the field potential measured at the LFP electrode, resulting in weaker coupling. This varying coupling is itself an important finding: it supports that the presence of electrophysiological oscillations is not sufficient to guarantee coherence between calcium and electrophysiological signals. Researchers using calcium imaging during propofol or ketamine anesthesia, or interpreting calcium dynamics as indices of electrophysiological oscillations under these agents, should exercise caution in drawing direct equivalences between modalities.

The spatial specificity analysis adds an important methodological consideration for studies combining calcium imaging with electrophysiology under anesthesia. PrL-LFP coherence with calcium signals was elevated but variable during control epochs across anesthetic states, confirming that the calcium signal reflects local prefrontal circuit activity. This finding aligns with prior work demonstrating that physical distance between calcium imaging and electrophysiological recording sites systematically influences coupling estimates and temporal correspondence between signals (Tort-Colet et al., 2023). Furthermore, because LFP dynamics during anesthesia are not spatially uniform across cortical regions (Sellers et al., 2013), coherence estimates derived from electrodes distant from the imaging site may not accurately reflect local calcium–electrophysiology coupling. Taken together, these results caution against treating surface electrophysiology as an interchangeable reference for locally recorded calcium signals, particularly when recording sites are not co-localized.

This study appears to be the first demonstration that calcium–LFP coupling diverges across anesthetics with distinct molecular mechanisms when measured using head-mounted, single-photon (i.e., miniscope) imaging. The present study extends and complements prior work in several important ways. Tort-Colet et al. (2023), the most directly comparable prior study, reported strong correlations between neuropil calcium signals and LFP measures during isoflurane anesthesia using two-photon microscopy in mice. The present findings suggest that such strong coupling cannot be assumed for other anesthetic agents and that the degree of coupling is specific to the pharmacological state. Moreover, the use of single-photon miniscope imaging here, rather than two-photon microscopy, extends the relevance of these findings to an increasingly common class of experimental preparations. Single-photon population imaging is broadly used in systems neuroscience contexts where two-photon access is impractical, and understanding the conditions under which its signals correspond to (or diverge from) electrophysiological measures is of broad practical importance (Celotto et al., 2020; Wei et al., 2020; Schwalm et al., 2017).

Together, these findings indicate that the calcium–electrophysiology relationship is strongly shaped by pharmacological and spatial context. The implications for the field are direct: calcium fluorescence should not be used as an unverified proxy for LFP or EEG activity across different conditions without empirical validation. Where such validation is unfeasible, modalities should be treated as complementary rather than interchangeable measures.

## LIMITATIONS

Several limitations of the present study should be considered when interpreting these findings. First, the use of normalized population fluorescence signals reflect the aggregate calcium dynamics of the sampled cortical region rather than the activity of individually resolved neurons. This is an inherent feature of the analytical approach, not a technical deficiency: population-level signals are well-suited to the research question of whether bulk calcium dynamics correspond to field potential measures at slow oscillation frequencies. Importantly, the observation that coupling strength varied across anesthetic conditions, despite identical imaging hardware and signal processing across all sessions, establishes that the differential coupling reflects pharmacological and circuit-level differences rather than methodological inconsistency. Notably, two-photon and single-photon imaging approaches address complementary questions: two-photon microscopy offers sharp resolution of individual neurons and is well-suited for characterizing their contribution to oscillatory dynamics (Tort-Colet et al., 2023; Wei et al., 2020); the single-photon population approach employed here averages in out-of-focus neural activity from above and below the focal plane and is more directly relevant to the growing class of systems neuroscience studies that use bulk or widefield fluorescence signals as indices of population activity. Future studies employing cell-type-specific expression of calcium indicators could further resolve which neuronal subpopulations drive condition-dependent coupling.

Second, natural sleep was not examined in this study. Although dexmedetomidine induces prominent cortical delta oscillations with some features resembling physiological sleep, anesthesia and natural sleep differ in their neuromodulatory environment, synaptic dynamics, and network-level organization (Brown et al., 2010). Consequently, the present results should be interpreted as reflecting anesthetic-specific modulation of cortical dynamics rather than as models of physiological sleep states. Future studies combining calcium imaging and electrophysiology during natural sleep will be important for determining how these relationships generalize beyond pharmacologically induced states.

Third, following their surgeries, animals were housed individually to prevent damage to cranial implants, which is standard practice in chronic recording preparations. The potential influence of individual housing on baseline neural activity cannot be entirely excluded; however, all animals were housed under identical conditions following their initial surgery, and the within-subject design compares each animal’s own baseline epoch to its drug-treatment epoch, minimizing the impact of any housing-related differences on the results.

Fourth, the sample size (*n* = *6* per condition), although low, is consistent with prior within-subject pharmacological imaging studies in rodents (You T et al., 2021; Xia et al., 2022; Friese et al., 2023) and was sufficient to detect the large effects observed under dexmedetomidine. These robust effect sizes support the reliability of the primary findings. In contrast, no enhancement of coupling was observed under ketamine or propofol. While smaller effects cannot be definitively excluded, the variability of small increases in coherence suggests that coherence enhancement is not a prominent feature of these agents under the present experimental conditions. Although animals were balanced by sex (3 male, 3 female), the sample size was insufficient to evaluate sex as a biological variable in calcium–electrophysiology coupling. Given known sex differences in anesthetic sensitivity and noradrenergic signaling, future studies with larger cohorts may help further refine estimates of effect magnitude and inter-animal variability across pharmacological states.

## CONCLUSION

In conclusion, while single-photon calcium imaging provides valuable and increasingly accessible insight into cortical population dynamics, its coupling with electrophysiological signals is not uniform across pharmacologically induced brain states. Using simultaneous calcium imaging and electrophysiology across 24 recording sessions spanning three mechanistically distinct anesthetics, we demonstrate that calcium–LFP coupling is significant under dexmedetomidine, particularly at higher doses associated with robust delta oscillations, but weaker under propofol and ketamine, despite all three agents producing prominent delta-wave electrophysiological activity. This differential coupling suggests pharmacologically specific, distinct neural circuit dynamics that generate coupling between intracellular calcium dynamics and population-level field potentials.

These findings carry direct methodological implications for the growing number of studies that use calcium imaging as a proxy for neural population activity. Calcium fluorescence signals should not be assumed to reflect LFP or EEG dynamics independent of the pharmacological or behavioral context in which they are recorded. Empirical validation of the calcium-electrophysiology relationship is warranted when conclusions are to be drawn about population-level electrophysiology from calcium dynamics, particularly in anesthesia, pharmacology, or other contexts in which brain state varies across conditions. Combining calcium imaging with concurrent electrophysiology, as demonstrated here, is critical for interpreting population neural dynamics under anesthesia and beyond.

## 4. Author Contributions

EDM, EWK, NP, RPF, LDR, ENB, and CJN Designed Research; EDM, RDF, and EW Performed Research; EDM, EWK, NP, and LDR Developed analytic tools; EDM, EWK, NP, LDR, CDR, and RPF Analyzed data; EDM, EWK, FT, CJN Wrote the paper

## 13. Acknowledgements

We thank the Mass General Brigham Department of Anesthesiology, Massachusetts General Hospital; the Department of Cell Biology and Physiology, Brigham Young University; and the Applied and Computational Mathematics program at Brigham Young University for their support.

## 16. Code Accessibility

The code/software described in the paper is freely available online. The code is available as Extended Data. The link to the code: https://github.com/elijah-keldsen/Ephysio_Calcium_Correlation_Analysis

---

